# Synthetic 3′ Untranslated Regions Derived from Endogenous Motifs Enhance Protein Expression in Mammalian Cells

**DOI:** 10.64898/2026.12.08.770166

**Authors:** Mikayla Fernholz, Charlotte Vandermeulen, George Thom, Si Nga Sou, Suzanne J. Gibson, Diane Hatton, Stuart A. Wilson, Ian Sudbery

## Abstract

Mammalian 3′ untranslated regions (3′ UTRs) encode post-transcriptional regulatory features that influence mRNA stability, translation efficiency, and protein output, yet they remain comparatively underexplored as engineering components for tuning transgene expression. Here, we develop a semi-synthetic framework for engineering mammalian 3′ UTRs by integrating endogenous motif enrichment with transcriptome-wide profiling of RNA stability and translation efficiency to tune protein expression in Chinese hamster ovary (CHO) cells. This analysis identified 49 sequence motifs associated with enhanced mRNA stability and translational output. These were assembled combinatorially into a library of over 3 million synthetic 3′ UTR sequences. High-throughput screening revealed distinct sequence-dependent effects on transcript stability, translation, and protein output. Prioritized synthetic 3′ UTRs increased protein expression up to twofold relative to controls. Enhanced expression was observed across a variety of coding sequence contexts, transient and stable expression systems, and multiple CHO host backgrounds. Together, these findings establish a scalable strategy for engineering synthetic mammalian 3′ UTRs from endogenous regulatory sequence features that enhance recombinant protein expression in CHO cells.

**GRAPHICAL ABSTRACT:** 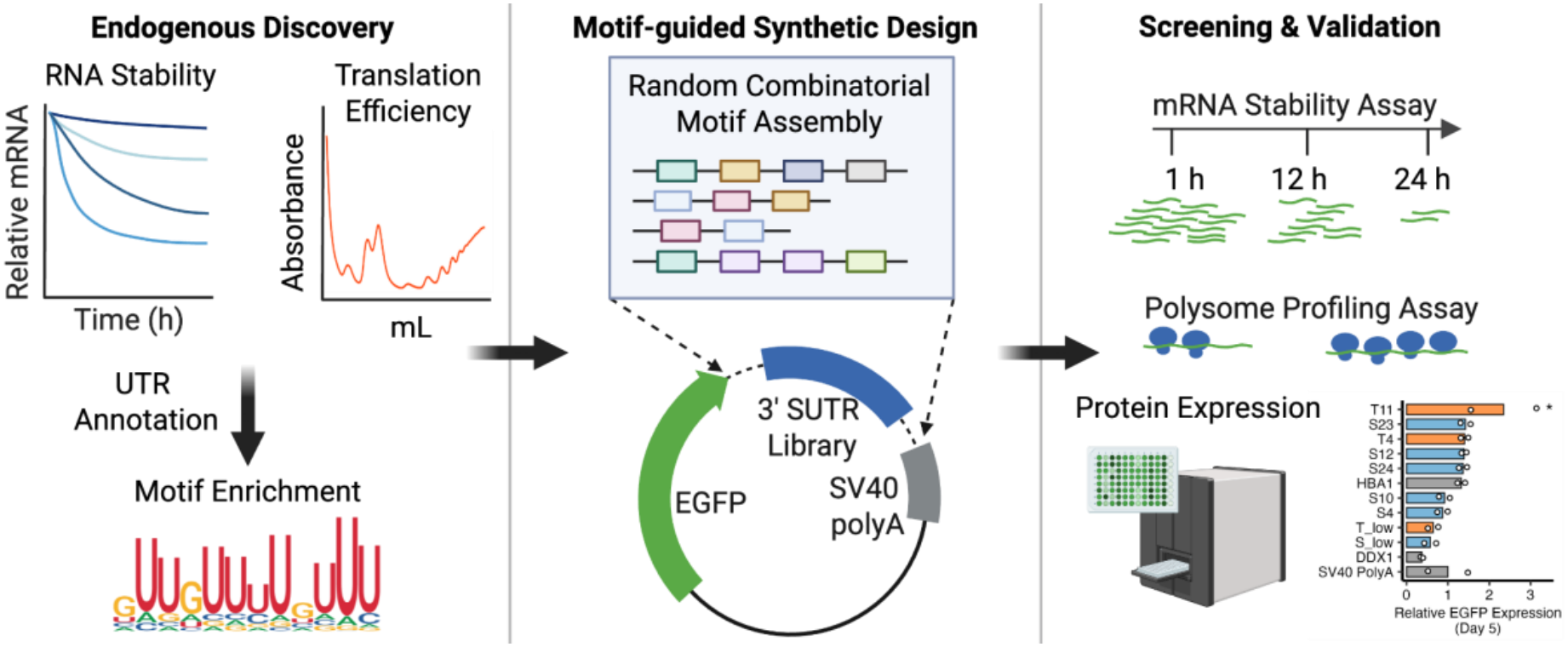

## INTRODUCTION

Controlled manipulation of gene expression is central to the optimization of recombinant protein production in mammalian cell systems. Chinese hamster ovary (CHO) cells remain the dominant host for biotherapeutic manufacturing owing to their scalability, productivity, and human-compatible post-translational modifications [1]. Although substantial gains in productivity have been achieved through engineering promoters, enhancers, codon usage, vector architecture, and cellular pathways influencing secretion and metabolism, emerging therapeutic modalities present new challenges that extend beyond maximizing expression alone [2, 3]. Complex products, including multi-subunit proteins and difficult-to-express biologics, often require precise control of expression stoichiometries across multiple genes and pathways to maximize product quality and yield. Consequently, post-transcriptional regulatory elements capable of tuning transgene expression beyond conventional transcriptional engineering approaches remain of considerable interest.

The 5′ and 3′ untranslated regions (UTRs) of mRNAs play a central role in post-transcriptional regulation and represent powerful substrates for engineering gene expression [4–6]. Regulatory elements within UTRs influence mRNA stability, translation, localization, and protein production through interactions with RNA binding proteins and miRNAs [7]. Recent transcriptome-wide studies and massively parallel reporter assays have substantially expanded our understanding of 3′ UTR-mediated regulation by identifying numerous regulatory elements within mammalian 3′ UTRs, including miRNA target sites, AU-rich elements, localization signals, and motifs associated with RNA processing [8–14]. In parallel, efforts in mRNA therapeutics have demonstrated that engineered 3′ UTRs can substantially enhance protein production using naturally occurring regulatory sequences and empirically optimized designs [9, 15]. However, despite extensive characterization of individual sequence features and global sequence properties of 3′ UTRs, the principles governing how these elements interact to determine post-transcriptional outcomes remain poorly understood. Regulatory activity of 3′ UTRs is often highly context dependent, with the effects of individual cis-regulatory elements influenced by surrounding sequence features and trans interactions, suggesting that 3′ UTR function emerges from combinations of sequence features rather than individual motifs [16–18].

In CHO expression systems, transgene design has typically relied on viral or mammalian polyadenylation signals and limited sets of endogenous UTRs associated with highly expressed genes [19]. Endogenous transcriptomes represent a rich source of regulatory features that have undergone evolutionary selection for function. However, naturally occurring sequences sample only a small fraction of possible regulatory architectures. Recombination of endogenous sequence features to generate synthetic combinations provides an opportunity to disentangle sequence-function relationships while exploring regulatory architectures inaccessible through naturally occurring transcript organization. Similar strategies have been successfully applied to promoter engineering, where combinatorial assembly of endogenous regulatory elements has enabled the development of synthetic promoters with tunable transcriptional outputs [20, 21]. We reasoned that analogous approaches could be applied to post-transcriptional regulation by recombining endogenous 3′ UTR features associated with transcript stability and translation.

Here, we describe the development of a semi-synthetic framework for 3′ UTR engineering based on combinatorial assembly of endogenous sequence features identified de novo from transcriptome-wide analyses. Using a high-throughput pooled screening approach in CHO cells, we systematically interrogated more than 3 million synthetic 3′ UTR architectures to uncover relationships between sequence composition, transcript stability and translation efficiency (TE). We validated a subset of the highest-scoring synthetic 3′ UTRs in reporter assays and confirmed reproducible modulation of protein expression across transient and stably integrated transgenes, and distinct protein products. This approach establishes a scalable strategy for decoding and engineering mammalian post-transcriptional regulation in 3′ UTRs.

## MATERIAL AND METHODS

### Cell culture

Chinese hamster ovary (CHO) cells were maintained in growth medium composed of CD CHO medium (Life technologies, UK) supplemented with 6 mM L-glutamine (Life technologies, UK) in a humidified incubator at 37 °C, 6% (v/v) CO_2_ with agitation at 140 rpm. Two CHO-K1-derived AstraZeneca production hosts were used in this study: Host A, the parental host used for the UTR screening platform, and Host B, a distinct CHO production host used for stable pool generation. Cells were subcultured every 3-4 days by seeding at 2 x 10^5^ cells/mL in growth medium. Cell viability and concentration were determined by a trypan blue exclusion assay using a Neubauer Improved Haemocytometer Counting Chamber (Hawksley, Lancing, UK) for transient assays or a Vi-Cell XR Cell Viability Analyzer for stable assays (Beckman-Coulter, High Wycombe, UK).

### Cell viability assay

1 x 10^4^ CHO cells were seeded per well of a 96-well plate the day before the experiment. Plates were centrifuged at 200 x g for 5 minutes and the culture medium exchanged with a serial dilution of 4-thiouridine (s^4^U; Sigma-Aldrich) in culture medium ranging from 0-250 μM. The culture medium was replaced every 3 hours for 24 hours and cell viability assessed by a CellTiter-Glo 2.0 Cell Viability Assay (Promega) according to the manufacturer. The relative luminescent signal was measured on a Sirius Luminometer (Berthold).

### SLAMseq in CHO cells

For each of three replicates, cells were seeded at 4 x 10^5^ cells/mL in 2 mL of growth medium on the day before the experiment. s^4^U -metabolic labelling was carried out by incubating CHO cells in growth medium supplemented with 25 μM s^4^U and the medium exchanged every 3 hours during the pulse by spinning the cells at 180 x g for 5 minutes, removing the supernatant and resuspending the pellet in fresh medium. A uridine cold chase was performed by washing cells twice with 1X PBS and resuspending in growth medium supplemented with 2.5 mM uridine (Sigma-Aldrich). RNA was harvested from cells at 0, 3, and 12 hours by total RNA extraction using TRIzol Reagent (Invitrogen) according to the manufacturer’s instructions. Extracted RNA was treated with TURBO DNase (Invitrogen) for 1 hour at 37 °C in the presence of RiboSafe RNase Inhibitor (Bioline), then extracted with an equal volume of phenol:chloroform:iso-amyl alcohol (125:24:1) (Sigma-Aldrich) and ethanol precipitated. Purified total RNA was quantified by a Qubit RNA BR Assay (Invitrogen) prior to alkylation of 2 μg RNA on thiol residues by iodoacetamide (10 mM). 500 ng of alkylated total RNA was used as input for generating 3′-end mRNA libraries using the QuantSeq 3′ mRNA-Seq Library Prep Kit FWD for Illumina V1 (Lexogen) with UMI Second Strand Synthesis Module for QuantSeq FWD (Lexogen), according to the user guide (Lexogen, 015UG009V0271). Sequencing was performed by Novogene (Cambridge, UK) on a NovaSeq 6000 (Illumina, PE150), generating ∼20 M read pairs per sample.

### Polysome profiling of endogenous CHO 3′ UTRs

For each of three replicates, 2 x 10^6^ cells from mid-exponential phase cultures were treated with growth medium supplemented with cycloheximide (0.1 mg/mL; Thermo Scientific Chemicals) for 10 minutes at 37 °C to stall ribosomes. Cells were washed with ice-cold PBS containing 0.1 mg/mL cycloheximide and resuspended in 450 µL of ice-cold lysis buffer (300 mM NaCl, 15 mM Tris-HCl (pH 7.5), 15 mM MgCl_2_, 40 U/mL Ribosafe (Meridian Bioscience Inc.), 0.5 mM DTT, 0.1 mg/mL cycloheximide, 0.5% Triton X-100, 1X cOmplete EDTA-free protease inhibitor cocktail (Roche)) for 5 minutes on ice. After lysis, nuclei were pelleted and removed by centrifugation (5,500 x g, 5 minutes), 50 μL of supernatant retained as a cytoplasmic control, and the remaining supernatant layered on top of 10-50% (w/v) sucrose gradients prepared using a Biocomp Instruments (Canada) gradient station. Gradients were centrifuged at 36,000 x rpm for 2 hours at 4 °C in a SW41 Ti rotor. Fractions were collected in continuous 400 μL aliquots while monitoring absorbance at 260 nm using the Biocomp gradient fractionator equipped with a Triax Flow Cell, lysed in TRIzol LS (1:1 v/v; Invitrogen) at room temperature for 10 minutes and RNA extracted according to the manufacturer’s instructions. RNA was pooled into cytoplasmic, ‘low’ (2-4 polysomes) and ‘high’ (5+ polysomes) samples according to the polysome profile trace, treated with TURBO DNase (Invitrogen) for 1 hour, then phenol-chloroform extracted and ethanol precipitated. RNA concentration was quantified with a Qubit RNA BR Assay and size assessed by an Agilent TapeStation High Sensitivity RNA ScreenTape Assay. mRNA-seq library preparation (with rRNA depletion) was conducted by Novogene (Cambridge, UK) and sequenced on a NovaSeq 6000 (Illumina, PE150) generating ∼20 M read pairs per sample.

### Generation of the CHO 3′ synthetic UTR (SUTR) oligonucleotide library

To generate a pool of 3′ SUTR sequences, the enriched 3′ UTR motifs were ordered as complementary single-stranded oligonucleotides (Sigma-Aldrich) with flanking sequences encoding partial *Xba*I and *Nhe*I recognition sites (Forward: 5′ CTAGC-Motif-T 3′, Reverse: 5′ CTAGA-Reverse Complement Motif-G) that enabled directional assembly (Supplementary Data 1, Table S1). The oligonucleotides were phosphorylated using T4 polynucleotide kinase and annealed by heating at 95 °C for 5 minutes, followed by cooling to 25 °C (0.1 °C/s) to generate double-stranded motif building blocks containing a single copy of each 3′ UTR motif. The motif building blocks were pooled at equal volumes, ethanol precipitated to concentrate, and ligated at the compatible cohesive ends with T4 DNA ligase (NEB) overnight at 16 °C. The pool of ligated molecules was digested with *Xba*I and *Nhe*I (400 U each) at 37 °C for 16 hours to remove products containing full restriction recognition sites associated with incorrect motif orientation, then ethanol precipitated. Library size was monitored by an Agilent TapeStation High Sensitivity D1000 ScreenTape Assay. A subsequent ligation and double digestion of the molecule pool was performed to increase median library size, then size selected to reduce products over 500 bp (Select-a-Size DNA Clean & Concentrator Magbead Kit, Zymo, Cambridge, UK).

### 3′ SUTR reporter library cloning and in vitro transcription

The 3′ SUTR reporter plasmid, EGFP-SV40pA, was generated by inserting the EGFP coding sequence into a proprietary parental plasmid (AstraZeneca) downstream of a human CMV (hCMV) promoter and upstream of an SV40 late polyadenylation signal (Supplementary Data 1, Table S2). A synthetic cloning site containing *Xba*I and *Nhe*I restriction recognition sites was inserted 10 bp downstream of EGFP coding sequence (CDS) and upstream of the SV40 late polyadenylation signal for subcloning in variable 3′ SUTR sequences. The 3′ SUTR oligonucleotide pool was ligated into the *Xba*I/*Nhe*I-digested EGFP-SV40pA plasmid with T4 ligase (16 °C, overnight), digested with *Xba*I and *Nhe*I for 1 hour (to ensure correct orientation) and purified by phenol:chloroform:isoamyl alcohol (25:24:1) extraction with ethanol precipitation. Bacterial transformations were performed by electroporation (Bio-Rad Micropulser Electroporator) into MegaX DH10B T1^R^ Electrocomp cells (Invitrogen) according to the manufacturer’s instructions and plated onto 15 cm ampicillin LB agar plates. Following overnight incubation at 37 °C, colonies (approximately 1.8 million in total) were scraped into 2 mL of LB, pooled on ice, and plasmid DNA extracted by QIAGEN Plasmid Plus Giga Kit. The plasmid library was PCR amplified with primers introducing a 5′ T7 promoter with an AG initiation sequence and an 81 nucleotide (nt) 3′ poly(A) sequence and purified on QIAquick spin columns according to manufacturer’s instructions (Supplementary Data 1, Table S1). 500 ng of template was in vitro transcribed (IVT) with a HiScribe T7 mRNA kit with CleanCap Reagent AG (NEB) and purified using MegaClear columns (Invitrogen). Resulting mRNA concentration was quantified by a Qubit RNA HS assay and size verified by agarose gel electrophoresis.

### 3′ SUTR RNA decay assay

For each of three biological replicates, three electroporations were performed (2 x 10^6^ cells, 5 μg IVT 3′ SUTR reporter library RNA per reaction) using the Neon transfection system (Invitrogen; 1700V, 1 x 20 ms pulse, 100 μL tip), pooled into 4 mL growth medium, and incubated under static conditions at 37 °C for 15 minutes. Cells were pelleted (200 x g for 5 minutes), washed twice with 1X PBS to remove residual exogenous RNA, resuspended in fresh growth medium, and seeded into T-25 flasks corresponding to each time point at 5 x 10^5^ cells/mL in 4 mL final volume. Cultures were maintained under static conditions at 37 °C and 6% CO_2_. At the indicated timepoints, cells were washed with 1X PBS and lysed in TRIzol reagent supplemented with an IVT *HBA1* 3′ UTR spike-in RNA added at a fixed amount to enable normalization across samples. RNA was column purified according to the Zymo Direct-zol RNA Miniprep Plus protocol (Cambridge Biosciences, UK), including on-column DNase I treatment, then RNA concentration and integrity assessed by a Qubit RNA BR assay (Invitrogen) and an Agilent TapeStation High Sensitivity RNA ScreenTape assay, respectively.

### 3′ SUTR translation efficiency assay

For each biological replicate, four electroporations were performed (2 x 10^6^ cells, 5 μg IVT 3′ SUTR reporter library RNA per reaction) using the Neon transfection system (Invitrogen) under the conditions described above. Electroporated cells were pooled into 4 mL of growth medium, incubated under static conditions at 37 °C for 15 minutes, washed twice with 1X PBS, and resuspended in 35 mL of pre-warmed growth medium. Flasks were then incubated under standard culture conditions for 4 hours, after which polysome profiling was performed as described above.

### Preparation of 3′ SUTR sequencing libraries

Targeted RNA-seq libraries were prepared from RNA isolated in 3′ SUTR decay and TE assays (2 μg for decay assay, 2.5 μg for translation assay) using QuantSeq-Flex (Lexogen) technology. A target-specific primer (250 nM final concentration) was used for reverse transcription with a QuantSeq-Flex First Strand Synthesis Module V2, according to the manufacturer’s instructions. The primer was composed of an Illumina Read 2 Sequencing Primer binding site and 19 bp of target-specific sequence common to all SUTR library members (Supplementary Fig. S1A; Supplementary Data 1, Table S3). Second strand synthesis was carried out with a QuantSeq-Flex Second Strand Synthesis Module V2 using a custom primer (375 nM final concentration) containing a partial Illumina Read 1 Sequencing Primer binding site, an 8 bp unique molecular identified (UMI), and 15 bp of target-specific sequence common to all SUTR library members. cDNA was purified with a Purification Module with Magnetic Beads (Lexogen) and amplified to introduce full Illumina adapters using a QuantSeq Library Amplification Module (Lexogen) with custom primers containing P5/P7 adapter sequences and unique dual indices (UDIs). Libraries were size-selected with SPRIselect beads (0.75x; Beckman Coulter) to deplete adapters. The DNA concentration and size were assessed with a Qubit dsDNA HS Assay (Invitrogen) and an Agilent TapeStation High Sensitivity D1000 DNA ScreenTape Assay, respectively. Libraries were sequenced on a NovaSeq X Plus Series (PE150) by Novogene (Cambridge, UK).

### Expression plasmids for transient screening assays

Individual 3′ SUTR sequences (Supplementary Data 1, Table S4) were synthesized as gBlocks (IDT) with Gibson-assembly-compatible overhangs, where size and complexity permitted, or synthesized as overlapping, single-stranded oligonucleotides and assembled into Gibson-assembly-compatible double-stranded DNA by overlap extension PCR (Supplementary Data 1, Tables S3 and S5). SUTR sequences were subsequently cloned into the EGFP-SV40pA plasmid by Gibson Assembly (NEBuilder HiFi DNA Assembly Master Mix, NEB) according to the manufacturer’s protocol. A transfection control plasmid expressing monomeric red fluorescent protein (mCherry) was generated by inserting the mCherry coding sequence into the same proprietary parental plasmid used to construct EGFP-SV40pA, downstream of the hCMV promoter and upstream of the SV40 late polyadenylation signal. In total, 52 individual SUTR constructs (EGFP-[SUTR]-SV40pA) were cloned, including 25 constructs selected from the 3′ SUTR decay assay (S1-24, S_low), 25 constructs selected from the 3′ SUTR TE assay (T1-14, T_low), and 2 control constructs (EGFP-HBA1UTR-SV40pA, and EGFP-DDX1UTR-SV40pA). A firefly luciferase reporter plasmid (FLuc-SV40pA) was generated by excising the EGFP coding sequence from the EGFP-SV40pA backbone by restriction digestion with *Fse*I and *Bst*BI, followed by insertion of the firefly luciferase coding sequence. For select SUTR candidates, the 3′ SUTR sequences were PCR amplified from EGFP-[SUTR]-SV40pA constructs and assembled into the FLuc-SV40pA plasmid, downstream of the Fluc coding sequence and upstream of SV40 late polyadenylation sequence.

### Transient EGFP-SUTR reporter assay

The 52 SUTR constructs selected from the stability and TE assays were screened in four biological replicates, consisting of 2 technical replicates each. For each biological replicate, 2 x 10^6^ cells were co-transfected with a single member of the EGFP-[SUTR]-SV40pA library (2.5 μg) and the mCherry transfection control plasmid (2.5 μg) by electroporation using the Neon transfection system as described above. Following transfection, cells were seeded in 6-well plates at 5 x 10^5^ cells/mL in 2 mL of growth medium. Internal controls (EGFP-HBA1UTR-SV40pA, EGFP-SV40pA, EGFP-DDX1UTR-SV40pA) were included with each assay to assess reproducibility of transfections and normalize SUTR expression across batches. Every 24 hours, from 24- to 96-hours post-transfection, 200 μL aliquots of cell suspension were centrifuged at 200 x g for 5 minutes, re-suspended in 100 μL 1X PBS, and transferred to black-walled, clear-bottom 96-well plates (Thermo Scientific). Fluorescence intensity was measured on a Hidex Sense Microplate reader with Hidex Sense Software (v0.5.64.0) in bottom-read mode with the following settings: EGFP (Excitation 485/10 nm, Emission 535/20 nm) and mCherry (Excitation 575/20 nm, Emission 610/20 nm). The fluorescence signal from non-transfected cells was subtracted and EGFP signal normalized to mCherry per well. Technical replicates were averaged and EGFP/mCherry ratios were min-max normalized to EGFP-SV40pA and EGFP-HBA1UTR-SV40pA to control for batch-to-batch variability across assays using the equation: Normalized EGFP expression = (EGFP-[SUTR]-SV40pA − EGPF-SV40pA)⁄(EGFP-HBA1UTR-SV40pA − EGFP-SV40pA).

### Transient luciferase-SUTR reporter assay

The candidate SUTR constructs prioritized from the EGFP reporter assay were cloned downstream of firefly luciferase, as previously described, and individually co-transfected with EGFP-SV40pA (1:1 mass ratio, 5 μg each) and sampled at 24 hour intervals for 96 hours as previously described. EGFP fluorescence was monitored using the setting described above, then cells were pelleted by centrifugation at 300 x g for 5 minutes, 50 μL of supernatant removed and replaced with 50 μL of ONE-Glo Luciferase Assay System (Promega) per well.

Following a 5 minute incubation at room temperature, luminescence was quantified within the Hidex Sense Microplate reader. Each construct was assessed in biological triplicate and technical duplicate. Background signal from non-transfected wells was subtracted, technical readings were averaged, and luminescence signal was normalized to EGPF fluorescence per well. Relative luciferase activity was normalized to FLuc-SV40pA at each time point.

### Expression plasmids for stable gene expression

Individual 3′ SUTR-SV40 polyA signal cassettes were PCR amplified from EGP plasmids used in transient screening, using primers introducing *Bsa*I sites to facilitate Golden Gate assembly as previously described [22]. Each assembly was constructed by cloning constant transcription units (hCMV promoter, 5′ UTR, EGP or Fc-Fusion protein coding sequence) and a variable 3′ SUTR with SV40 polyA into the destination expression vector, pVec-GG, by Golden Gate assembly (NEB) according to the manufacturer’s instructions. Plasmid sequences were verified by whole plasmid DNA sequencing (Azenta, UK).

### Stable transfections

Stable CHO pools were constructed by introducing *Pvu*I-linearized SUTR plasmid constructs co-expressing a glutamine synthetase selection marker into CHO cells (1 x 10^7^ cells) by electroporation using the Amaxa Nucleofector system (Lonza, Slough, UK). Transfected cells were cultured in AstraZeneca proprietary medium overnight to recover, followed by selection with methionine sulfoxamine (MSX, Sigma-Aldrich, UK). Cultures were expanded, seeded at 0.7 x 10^6^ cells/mL in AstraZeneca proprietary medium, and subjected to a fed-batch process using bolus additions of nutrient feeds. For EGFP pools, fed-batch cultures were maintained for 7 days in 24-square well, V-bottom 10 mL/well polypropylene plates (Polvair Sciences) in a final volume of 3 mL. Fluorescence was monitored on day 1, 3, 5 and 7 by transferring cell supernatant to black-walled, clear-bottom 96-well plates (Thermo Scientific) and measured by a Revvity EnVision Nexus Plate Reader with Kaleido Software (v4.1.3100.102) and an FITC PicoGreen filter module (Excitation 485/20 nm | Emission 535/40 nm). For Fc-fusion pools, fed-batch cultures were maintained for 11 days in Erlenmeyer flasks with vented caps (Corning) in a final volume of 45 mL. On day 7, 9, and 11 the cell culture supernatant (0.5 mL) was clarified by centrifugation (1000 x g, 5 minutes) and recombinant protein titer quantified by protein A high-performance liquid chromatography (HPLC) on an Agilent HP1100 or HP1200 (Agilent Technologies, Santa Clara, CA, USA) by comparison with a calibration curve [23]. Cell specific productivity (qP, pg/cell/day) was calculated as: qP = Th⁄CCTf, where Th is the harvest titer and CCTf is the cumulative cell time on Day 11. Viable cell number (VCN) was determined by a Vi-Cell XR Cell Viability Analyzer throughout.

### RT-qPCR of candidate SUTRs

Candidate SUTRs were in vitro transcribed, transiently transfected into CHO cells as described for the 3’ SUTR RNA decay assay using the Neon transfection system and RNA was extracted at 4, 8, and 24 hours post-transfection. Reverse transcription was conducted using a High Capacity cDNA Reverse Transcription Kit (Applied Biosystems) with 20X oligo(dT)_18_ primer (Thermo Scientific). RT-qPCR was performed using a SensiMix SYBR Hi-ROX Kit (Meridian Bioscience) on a Rotor-Gene Q 2plex System (Qiagen).

### 3′ end mRNA SLAMseq data analysis

Raw reads were trimmed using cutadapt v3.5, deduplicated by UMI-tools v1.0.1, and processed with Digital Unmasking of Nucleotide conversion-containing k-mers (DUNK) software, SLAMDUNK v0.4.3, for alignment and quantification of T>C conversions against the *Cricetulus griseus* PICR genome (GCF_003668045.1) [24–26]. The maximum read length was set to 150 bp. Transcripts were filtered for CPM > 1 in at least two of three biological replicates and counts normalized to the mean of the 0 hour time point for each transcript. RNA decay rate was estimated by fitting an exponential decay model (N(t) = N_0_e^-λt^) with the optim function in R (v4.3.1), minimizing the residual sum of squares. Half-life was derived as, t _1/2_ = ln 2⁄*λ*. Percentile and empirical bootstrapped confidence intervals were calculated for each half-life from 1,000 bootstrap replicates. Transcripts with poorly fitted decay estimates (negative half-lives, half-lives >24 h, confidence intervals >24 h, or estimates falling outside of their confidence intervals) were excluded. The resulting decay rates and half-life estimates with their corresponding confidence intervals are provided in Supplementary Data 2.

### Extended mRNA 3′-end annotation from QuantSeq

QuantSeq Read2 data was pre-processed using cutadapt to remove homopolymer tails and reads shorter than 20 nt were discarded. Trimmed reads were aligned to the *Cricetulus griseus* PICR genome using STAR v2.7.9a [27], retaining only uniquely mapping reads (MAPQ=255). Internal priming artefacts were removed using sequence-based filtering adapted from Gruber et al. [28], excluding reads with A-rich sequences at the priming site. 3′ transcript ends were identified by aggregating 5′ read ends using an iterative clustering, sliding window approach [29]. Putative cleavage sites were defined by local maxima within ± 12 nt windows, quantified as reads per million (RPM), and filtered to retain clusters with ≥1 RPM at the peak position and ≥2 RPM within the window. Clusters were merged across all SLAMseq samples and retained if present in at least two replicates with ≥90% overlap and not overlapping coding sequences or 5′ UTRs. Candidate sites were assigned to the nearest annotated gene (Ensembl, release 105) within 5 kb downstream of the stop codon. For each transcript, the dominant site (highest normalized peak height) was selected as the mRNA cleavage site and defined as the 3′ UTR end coordinate. Sites were merged with existing Ensembl 3′ UTR annotations (release 105), retaining the longest isoform where multiple isoforms existed. Final 3′ UTR annotations (Supplementary Data 3) were compared to Ensembl references to assess overlap and novelty, and sequence context surrounding the cleavage sites was analyzed.

### Translation efficiency analysis from endogenous polysome profiling

Paired-end RNA-seq reads were trimmed using cutadapt and quantified using Salmon v1.6.0 against a decoy-aware transcriptome index derived from the *Cricetulus griseus* PICR genome (GCF_003668045.1) and Ensembl annotation (release 105). Transcript-level abundance estimates were imported into R using tximport v1.30.0 [30], retaining transcript-level resolution, and lowly expressed transcripts (total counts <10 across samples) were excluded. Data were normalized using the median-of-ratios method implemented in DESeq2 v1.44.0 [31], and variance-stabilizing transformation applied. TE was calculated per replicate as a weighted ratio of polysome-associated RNA to cytoplasmic RNA: TE = (3 ∗ *n*_low_ + 22.5 ∗ *n*_high_)⁄*n*_cyto_. Weights correspond to the average number of ribosomes in the pooled fractions (‘low’ or ‘high’), as determined from polysome profiles, with a ceiling of ∼40 ribosomes per transcript in the highest fraction [32]. Transcript-level TE estimates are provided in Supplementary Data 4.

### Lasso regression modeling of CDS features

Codon frequencies were calculated using Biostrings (oligonucleotideFrequency; v2.72.1) and normalized by total codon count per transcript, with CDS length included as an additional feature. All predictors were Z-score normalized and half-life or TE values were log-transformed. LASSO regression was used to predict half-life or TE from normalized codon frequencies and CDS length. Modeling was implemented in R using glmnet v4.1.10 and caret v7.0.1. The data were partitioned into 85% training and 15% test sets, and to prevent information leakage, only one representative transcript per gene (longest CDS) was included during training and validation. The optimal regularization parameter (lambda) was selected by 5-fold cross-validation on the training set, evaluating a grid of 500 lambda values spanning 10^-5^ to 10^5^. The final model was refitted using the entire training dataset with the selected lambda before validation on the testing set. Model performance was assessed using root mean squared error (RMSE) and R^2^. Residuals (observed minus predicted values) were calculated and used to rank transcripts after variance attributed to CDS features was removed.

### Motif enrichment in 3′ UTRs

Transcript rankings by half-life, TE, or LASSO residuals were used to stratify transcripts into high- and low-ranked sets for motif enrichment in corresponding 3′ UTR sequences using STREME, FIRE, and HOMER [33–35]. STREME (v5.4.1) was run with high- (top 20%) and low-ranked (bottom 20%) transcript sets used reciprocally as foreground and background (-p/-n; minw=6, maxw=12, --evalue=0.1, --rna). FIRE was applied to 3′ UTR FASTA sequences with an associated ranking using k-mer lengths of 6-8 nt and -nodups=1. Motifs present in ≥25% of sequences were retained and redundant motifs collapsed by alignment. HOMER findMotifs.pl was run (-rna, -len 6, 8, 10, 12, -noknown, -noweight, -nogo, -fdr 100 -p 8) using all detected 3′ UTRs as background. Motifs from STREME and HOMER were converted to MEME format and merged using meme2meme (MEME suite, v5.4.1). Redundant motifs were collapsed with TomTom v5.4.1 (q < 0.1; -norc), and overlap between high- and low-ranked sets was assessed using the same threshold, with low-ranked motifs removed from the high-ranking set. Motifs containing AUAAA or matching miRNA seed sequences (miRBase, release 22) were removed using universalmotif v1.20.0 [36]. Remaining motifs were filtered to remove homopolymers (≥6 nt) and substrings of longer motifs. Pairwise motif similarity was computed with Biostrings pairwiseAlignment (overlap method; mismatch=-6, gap=20, gap extension=50). Motifs with scores ≥6 were clustered and refined by multiple sequence alignment with msa v1.34.0 (ClustalOmega) [37]. A consensus motif was selected per cluster by manual evaluation, prioritizing motifs observed across multiple rankings (Supplementary Data 1, Table S3).

### Quantification of 3′ SUTR sequences from SUTR library decay and translation screening assays

Adapters were trimmed from reads with cutadapt. Paired-end reads were merged into a single contiguous read based on their overlapping regions using NGmerge v0.3 (-m 30, -p 0.1, -i) [38]. For 3′ SUTR RNA decay assay, reads mapping to IVT *HBA1* 3′ UTR spike-in RNA were quantified with Bowtie2 v2.4.5 and removed. A custom Python script was used to identify and count SUTRs based on their motif content and counts were deduplicated with the UMI-tools API.

### Calculating SUTR stability and translation efficiency

SUTR counts from the 3′ SUTR RNA decay assay were filtered to retain sequences with ≥1 count at the 1 hour timepoint in at least one biological replicate, and ≥1 count at 12 and 24 hour timepoints in at least two biological replicates, to ensure sufficient detection across timepoints for RNA decay estimation. SUTR counts were modeled over time using DESeq2 (design = ∼time, where time was modeled as a continuous covariate). Spike-in-normalized counts (spike-in counts per sample divided by median spike-in counts) were supplied as size factors to account for overall decay of RNA per sample. SUTRs were filtered for log_2_ fold-changes < 0 (positive decay rate) and padj < 0.1, to select decaying SUTRs. Half-life estimates were calculated as t_1/2_ = 1⁄− log_2_ fold-change. SUTR sequences and their corresponding estimated half-lives and DESeq2 output used for half-life estimation are provided in Supplementary Data 5.

TE was calculated independently for each biological replicate. SUTR counts were filtered for > 1 count in two biological replicates of the cytoplasmic fraction and either the ‘low’ or ‘high’ polysome fraction. Counts were normalized by DESeq size factor normalization and TE calculated as previously described. Following TE calculation, SUTRs were ranked according to TE within each replicate, and a consensus rank was generated by taking the worst (highest numerical) replicate rank observed for each SUTR. Final rankings were assigned based on this value, thereby prioritizing SUTRs that consistently exhibited high TE across replicates and penalizing constructs whose apparent performance was driven by a single replicate. SUTR sequences and their corresponding TE estimates and rank are provided in Supplementary Data 6.

### Statistical analysis and data visualization

All statistical analyses and data visualization were performed in R. Data are presented as mean ± SD or SEM, as indicated in the figure legends. Correlation coefficients and *P* values were determined using the cor.test() function in the stats package, with *P* values < 0.05 considered significant. Statistical significance is denoted as follows: \**P* < 0.05, \*\**P* < 0.01; \*\*\**P* < 0.001, \*\*\*\**P* < 0.0001. Comparison among stable CHO pools was performed using one-way ANOVA followed by Dunnet’s post-hoc test.

### Code and data availability

All custom code used in this manuscript is available on Zenodo at DOI 10.5281/zenodo.24683477. Next generation sequencing data is available at NCBI Gene Expression Omnibus (GEO), GSE356203.

## RESULTS

### Identification of endogenous 3′ UTR features associated with mRNA stability and **translation**

To identify endogenous 3′ UTR sequence features associated with post-transcriptional regulation in CHO cells that could be leveraged in synthetic UTR designs, we profiled mRNA stability and TE transcriptome-wide using SLAMseq and TrIP-seq, respectively (Fig. 1A-C) [39, 32]. These complementary datasets enabled transcript-matched comparison of transcript decay and ribosome loading within a common cellular context. For mRNA stability measurements, cells were pulse-labelled with 4-thiouridine (4sU), and transcript half-lives were estimated by fitting exponential decay models to T>C conversion rates derived from QuantSeq libraries. Read 2 sequences from QuantSeq were additionally used to refine Ensembl v105 CHO 3′ UTR annotations using a 3P-seq-like approach, increasing the number of transcripts with defined 3′ UTR termini from 11,928 to 17,906 and extending median annotated 3′ UTR length by 134 nt (Supplementary Fig. S1B; Supplementary Data 3) [29]. Following quality filtering (Supplementary Fig. S1C-D), half-life estimates were obtained for 10,402 transcripts, with a median half-life of 5.6 hours (Fig. 1A; Supplementary Data 2).

**Figure 1.**
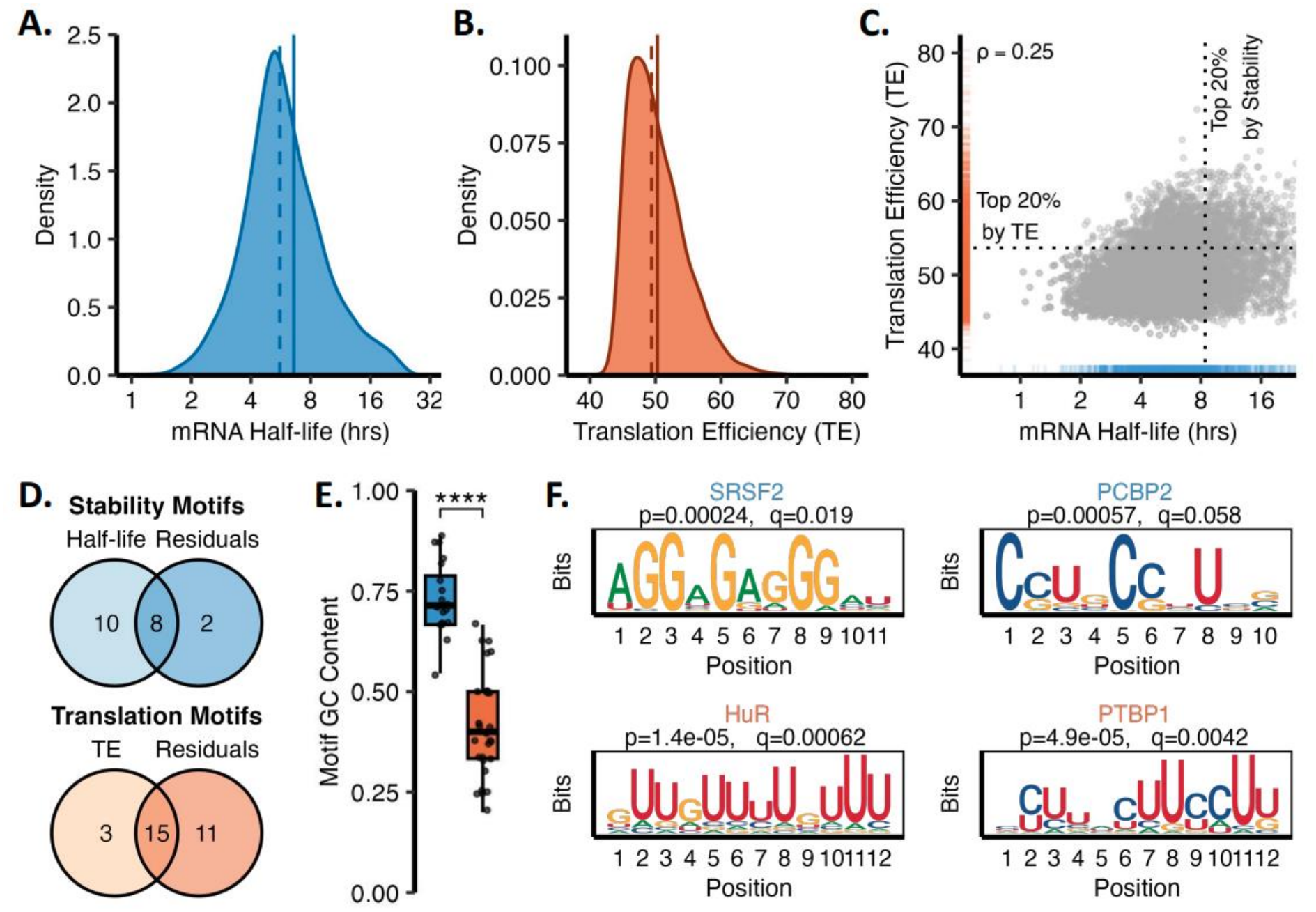
Distinct endogenous 3′ UTR sequence features are associated with transcript stability and translation efficiency (TE). (**A**) Density distribution of estimated transcript half-lives in hours (hrs) measured by SLAMseq in CHO cells (n = 10,402). Dashed and dotted lines indicate median and mean mRNA half-lives (5.6 hrs and 6.6 hrs, respectively). (**B**) Density distribution of translation efficiency values determined from polysome profiling in CHO cells (n = 13,951). Dashed and dotted lines indicate median and mean TE (49.4 and 50.3, respectively). (**C**) Relationship between mRNA stability (hrs; SLAMseq) and TE (TrIP-seq). Gray points denote individual transcripts measured in both assays (n = 8,085). Dotted lines indicate the thresholds used to define the top 20% of transcripts ranked by mRNA half-life or TE for downstream independent motif enrichment analyses. Colored tick marks along the x- and y-axes indicate transcripts with measurements from only one dataset (blue = SLAMseq only, n = 1,904; orange = TrIP-seq only, n = 4,961). Spearman’s correlation coefficient (*ρ*) between half-life and TE measurements is indicated. (**D**) Overlap of de novo motifs identified from motif enrichment in the top 20% of transcripts by ranking (half-life, TE, CDS-corrected residuals). (**E**) Difference in GC content of enriched motifs derived from stability (n = 20, blue) or translation (n = 29, orange) measurements of endogenous 3′ UTRs (\*\*\*\**P* < 0.0001, Welch’s t-test, mean(GC) stability = 0.73, mean(GC) translation = 0.42). (**F**) Sequence logos of selected RNA-binding protein motifs identified by TOMTOM motif comparison. Shown are representative motifs associated with mRNA stability (blue) and translation (orange) selected from the top hits ranked by *P*-value. Logos show information content in bits across motif positions.

Translation efficiency was determined by polysome profiling coupled with RNA sequencing from low-polysome (2-4 ribosomes), high-polysome (5+ ribosomes), and total cytoplasmic fractions (Fig. 1B; Supplementary Fig. S1E). TE estimates were highly reproducible between biological replicates (Pearson’s *r* = 0.76-0.93, Supplementary Fig. S1F) and were generated for 13,951 transcripts (Supplementary Data 4). Comparison of transcripts quantified in both datasets (n = 8,085) revealed only a modest positive relationship between mRNA half-life and TE (Spearman’s *ρ* = 0.25, *P* < 0.0001; Fig. 1C), suggesting transcript stability and TE capture distinct aspects of post-transcriptional regulation and may therefore contribute complementary sequence features for synthetic UTR design.

We next sought to identify 3′ UTR sequence features associated with stability or TE rankings. Transcript rankings were adjusted for coding sequence effects using LASSO regression models trained on CDS length and codon frequencies, both of which have been implicated in post-transcriptional regulation [40–42]. Separate models were trained for mRNA half-life and TE, and residuals, which represent the variance in half-life or TE not accounted for by codon frequency, were used for downstream motif enrichment analyses. The models explained 16% and 11% of variance in half-life and TE, respectively (Supplementary Fig. S2A-B), consistent with previous reports that CDS features account for modest but measurable components of post-transcriptional regulation in vertebrates [40, 42]. Residualization reduced associations between half-life or TE ranking and CDS-derived features, including CDS length and GC content, supporting depletion of CDS-associated signal prior to 3′ UTR motif discovery (Supplementary Fig. S2C).

Motif enrichment analysis was performed using STREME, FIRE, and HOMER on both raw and residual half-life and TE rankings [33–35]. While residual-based rankings reduce the influence of coding-sequence-associated effects, exclusive use of residual rankings may exclude transcripts in which UTR- and CDS-mediated regulatory features act in the same direction. Therefore, both ranking strategies were retained to capture UTR-associated motifs that may covary with favorable CDS features.

For each ranking, motifs enriched among transcripts in the upper or lower 20% of the distribution were identified using the three complementary motif discovery approaches. Across all analyses, 61 motifs were associated with high-ranking transcripts and 100 motifs associated with low-ranking transcripts (Supplementary Fig. S2D). Candidate motifs from the high-ranking transcripts were filtered to remove those enriched among low-ranking transcripts, motifs resembling seed sequences of annotated *Cricetulus griseus* miRNAs in miRBase, homopolymeric sequences, and the canonical polyadenylation signal motif. These filters were applied to prioritize candidate sequence elements associated with increased transcript stability or translation and to avoid incorporating motifs likely to promote transcript destabilization, miRNA-mediated repression, or altered 3′ end processing, which might compromise protein expression. Remaining motifs were consolidated by sequence similarity to generate a final set of 49 non-redundant motifs for downstream analysis (Supplementary Data 1, Table S1).

The final motif set comprised 20 motifs associated with transcript stability and 29 motifs associated with TE, with no overlap between the two classes. Both raw and residual ranking strategies contributed unique motifs, indicating that neither approach alone fully captured the spectrum of UTR-associated features. Residual-based analyses recovered additional and partially overlapping motifs relative to analyses performed on raw rankings alone (Fig. 1D), suggesting that coding-sequence-associated effects may obscure detection of UTR-mediated regulatory features. Stability-associated motifs displayed significantly higher GC content than translation-associated motifs (mean = 0.73 v. 0.42, Welch’s t-test, *P* < 0.0001; Fig. 1E). Comparison to known RNA-binding protein (RBP) motifs identified similarities to reported binding sites for SRSF2 and PCBP2 among stability-associated motifs and HuR and PTBP1 among translation-associated motifs (Fig. 1F; Supplementary Fig. S2E), supporting the biological plausibility of the identified motif classes. Together, these findings suggest that transcript stability and TE are regulated by partially distinct endogenous 3′ UTR features. The resulting motif set provided the building blocks used for construction of a large semi-synthetic 3′ UTR library, enabling systematic evaluation of how these features influence transgene expression in CHO cells.

### Design and construction of a semi-rational synthetic 3′ UTR library enriched for **endogenous regulatory motifs**

To experimentally test whether endogenous stability- and translation-associated motifs could be recombined to modulate gene expression, we constructed a semi-rational synthetic 3′ UTR (SUTR) library from the 49 motifs identified above. Unlike random sequence libraries, this approach preferentially samples combinations of motifs associated with desired post-transcriptional properties while maintaining substantial sequence diversity.

Motifs were assembled combinatorially using iterative ligation and restriction-based cloning to generate diverse UTR architectures containing multiple motif combinations (Supplementary Fig. S3A). Within each SUTR, motifs were separated by constant linker sequences to permit spacing between adjacent motifs and facilitate directional assembly. SUTRs were cloned into a constant vector context downstream of an EGFP coding sequence and upstream of an SV40 polyadenylation signal (Fig 2A). Pilot sequencing of the resulting plasmid pool confirmed broad and approximately uniform representation of the motif set across ∼3 x 10^6^ unique SUTR architectures, with motif frequencies reaching an expected abundance of 2.04% (mean absolute deviation = 0.38%; Supplementary Fig. S3B). SUTR insert lengths ranged from 119-256 nucleotides with a median length of 170 nucleotides, and constructs contained a median of 11 motifs per SUTR (Supplementary Fig. S3C-D), enabling extensive sampling of higher-order motif combinations and potential regulatory interactions. These data indicate that the SUTR library achieved broad and balanced sampling of endogenous regulatory motifs and provided a high-complexity platform for systematic interrogation of SUTR architecture.

**Figure 2.**
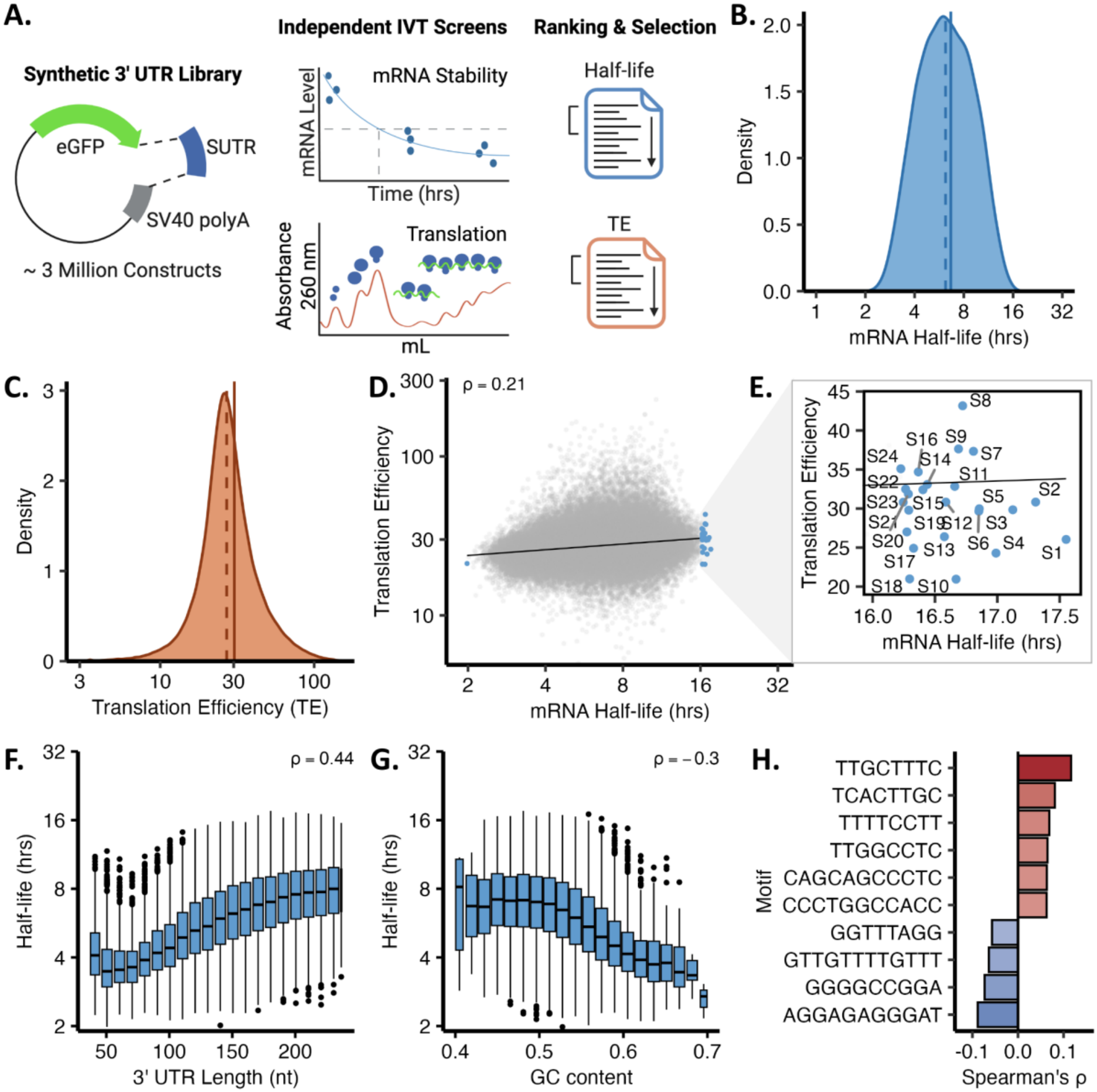
Semi-synthetic recombination of endogenous features generates diverse post-transcriptional behaviors. (**A**) Overview of the synthetic 3′ UTR screening workflow. A library of ∼3 million unique reporter constructs was generated by ligating synthetic 3′ UTRs composed of randomly concatenated motifs downstream of EGFP and upstream of SV40 polyadenylation signal. The SUTR plasmid library was in vitro transcribed, and two independent screens were performed to measure mRNA stability (top) and translation efficiency (bottom). Constructs were ranked according to highest estimated mRNA half-life and a consensus TE rank defined as the worst replicate rank for each SUTR to select top-performing sequences. (**B**) Density distribution of estimated mRNA half-lives (hours, hrs) across the synthetic 3′ UTR library measured in the stability screen after filtering for significant decay estimates (padj < 0.1; n = 83,300 SUTRs). Dashed and dotted lines indicate median and mean mRNA half-lives (6.2 hrs and 6.7 hrs, respectively). (**C**) Density distribution of TE values across the synthetic 3′ UTR library measured in the translation screen (n = 693,216). Dashed and dotted lines indicate median and mean TE (27 and 30.3, respectively). (**D**) Scatterplot showing the relationship between mean TE and mRNA half-life (hrs) for SUTRs measured in both IVT screens (n = 83,240). Both axes are displayed on a log10 scale. Gray points represent individual SUTRs, and blue points indicate the stability candidates selected for further investigation (including one low stability sequence). The solid line denotes the linear trend; Spearman’s correlation coefficient (*ρ*) between half-life and TE measurements is indicated. (**E**) Expanded view of the selected stability SUTRs (S1-S24) from (D). (**F**, **G**) Binned boxplots of 3′ UTR features and mRNA half-life (hrs). Each box represents SUTRs grouped into 20 equal-width bins across the range of 3′ UTR length (F) or GC content (G). Boxes span the interquartile range, with median line indicated. Spearman correlation coefficients and *P* values were determined using all unbinned data. (**H**) Spearman correlation coefficients between individual motif counts per SUTR and mRNA half-life residuals across all SUTRs from the stability screen, after regressing out 3′ UTR GC content and length. Top ten strongest significant motifs (FDR < 0.05) are displayed. Color indicates stabilizing motifs (positively correlated with half-life, warm color) and destabilizing motifs (negatively correlated with half-life, cool color).

### High-throughput screening reveals diverse effects of synthetic 3′ UTRs on mRNA **stability and translation**

To systematically evaluate how SUTR architectures influence mRNA stability and translation, the plasmid library was *in vitro* transcribed to generate capped and polyadenylated mRNAs, which were subsequently profiled using parallel stability and translation assays (Fig. 2A). For stability profiling, CHO cells were transfected with the IVT SUTR library, RNA collected at 1, 12, and 24 hours, and subjected to RNA-sequencing using a custom library preparation that specifically selected for the SUTR RNAs and included the addition of random UMIs to amplified molecules (Supplementary Fig. S1A). To account for changes in total RNA abundance over the time course, transcript counts were normalized using an exogenous spike-in control (Supplementary Fig. S4A). Half-life estimates were derived for 83,300 SUTRs from exponential decay fits (Fig. 2B; Supplementary Data 5).

Principal component analysis confirmed clustering of samples by time and replicate, and representative decay profiles showed fits consistent with first-order decay kinetics (Supplementary Fig. S4B-C). Estimated mRNA half-lives spanned approximately 2-17 hours, with a median half-life of 6.2 hours, demonstrating that combinatorial arrangement of the identified motifs generated a broad spectrum of stability phenotypes.

To profile TE, SUTRs were recovered at four hours following transfection of the IVT SUTR library into CHO cells and subjected to polysome profiling. Polysome fractionation of transfected samples produced consistent absorbance profiles across replicates, confirming reproducible separation of distinct polysome peaks (Supplementary Fig. S4D). SUTRs were retained for analysis if they were detected in the cytoplasmic fraction and at least one polysome fraction (low or high) in a minimum of two biological replicates. Following filtering, TE rankings were obtained for 693,216 unique SUTRs (Supplementary Data 6). TE values spanned a broad dynamic range, with a median TE of 27, indicating that combinatorial assembly of endogenous motifs generated diverse translational outputs (Fig. 2C).

Pairwise correlations of construct-level TE measurements between biological replicates were low (Pearson’s *r* = 0.02-0.04; Supplementary Fig. S4E), likely reflecting sparse sampling of individual SUTRs within the highly complex pooled library. Nevertheless, SUTR recovery was highly reproducible across replicates; 637,359 constructs were observed in all cytoplasmic samples and 693,216 met the criteria for downstream analysis. Downstream analyses therefore employed consensus TE rankings as a conservative choice that prioritized SUTRs exhibiting consistently high TE across replicates rather than those driven by a single replicate-specific TE estimate.

The parallel stability and translation screens enabled transcript-matched assessment of mRNA stability and TE across individual SUTRs. Because estimation of mRNA half-life required fitting decay profiles across multiple time points, fewer SUTRs were retained in the stability screen than the translation screen (Supplementary Fig. S4F). Comparison of stability and translation measurements for SUTRs quantified in both assays (n = 83,240) revealed a weak positive association between half-life and TE (*ρ* = 0.21, *P* < 0.0001; Fig. 2D). This relationship closely mirrored that observed for endogenous transcripts (Fig. 1C), suggesting that synthetic combinations of endogenous regulatory motifs recapitulate the partial coupling between mRNA stability and translation observed in native transcripts.

Sequence feature analysis of SUTRs in the stability screen revealed that longer 3′ UTRs were associated with increased mRNA stability (*ρ* = 0.44, *P* < 2.2e-16; Fig. 2F). It is possible that accumulation of multiple regulatory motifs may contribute additively to transcript stabilization, although these relationships appear non-linear across the distribution. Stability-associated endogenous motifs were generally GC-rich (Fig. 1E), however higher overall SUTR GC content was associated with reduced stability, indicating that motif-specific effects are not explained solely by global nucleotide composition (*ρ* = −0.3, *P* < 2.2e-16; Fig. 2G). To identify motif-level effects contributing to stability independently of global sequence features, residual half-life values were obtained from a linear model incorporating SUTR length and GC content and Spearman correlations were calculated between motif frequency and residual half-life. Among significant associations, the 10 motifs with the strongest absolute effect size were positively or negatively associated with stability, indicating that specific endogenous regulatory elements retain stability-associated effects within synthetic 3′ UTR architectures (Fig. 2H). Together, these findings demonstrate that combinatorial assembly of endogenous motifs generates diverse post-transcriptional phenotypes, facilitating the identification of candidate SUTRs for further characterization.

### Synthetic 3′ UTRs identified in pooled screens reproducibly enhance protein **expression in CHO cells**

To determine whether the molecular phenotypes identified in the pooled screens translated into enhanced protein expression in CHO cells, top-ranked SUTRs were evaluated in an independent reporter assay. Candidates comprised 24 stability-derived SUTRs with the highest half-lives (S1-S24) and 24 translation-derived SUTRs with the highest TE rankings (T1-T24), and the lowest-ranking SUTR from each screen as controls (Fig. 2E). In total, 50 candidate SUTRs were selected for validation.

Individual SUTRs were cloned downstream of an EGFP coding sequence and upstream of the SV40 polyadenylation signal. Three additional reference constructs were included for benchmarking: HBA1, a positive control derived from the human alpha-globin 3′ UTR that is associated with high mRNA stability [43]; DDX1, an endogenous CHO 3′ UTR selected from the SLAMseq dataset as a representative endogenous comparator (t_1/2_ = 4.6 hrs); and Empty, which contained only the SUTR cloning site and SV40 polyadenylation signal. To control for transfection-to-transfection variability, all constructs were co-transfected with a constitutively expressed mCherry reporter and expression was quantified as the EGFP/mCherry ratio every 24 hours for a total of 96 hours. HBA1 and Empty controls exhibited highly reproducible separation in expression profiles across nine independent experimental runs, providing consistent upper and lower benchmarks for evaluation of relative SUTR expression (Fig. 3A). To facilitate comparison across independent experimental runs, EGFP/mCherry ratios were normalized relative to the Empty and HBA1 controls, which defined the lower (0%) and upper (100%) reference points, respectively.

**Figure 3.**
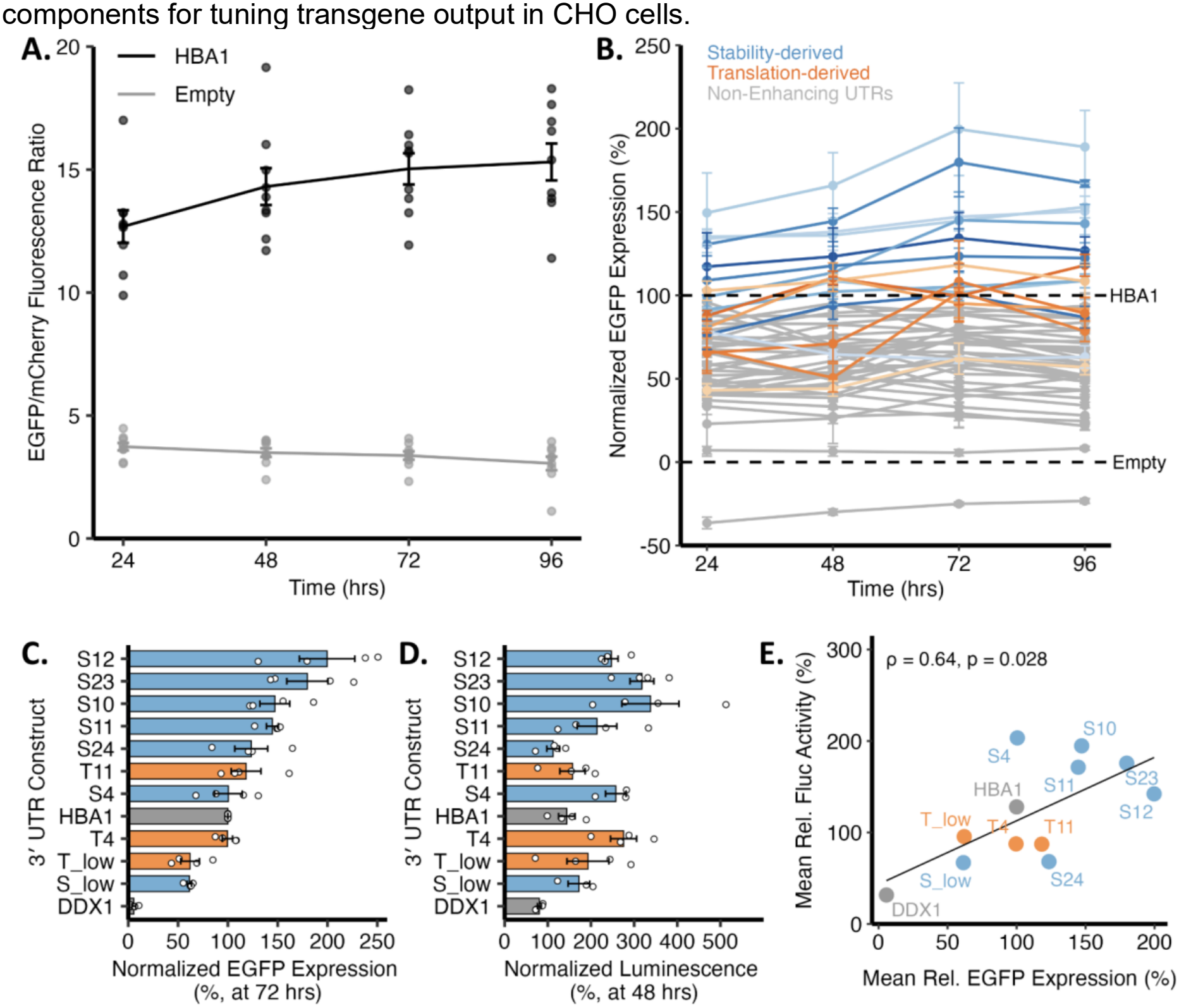
Synthetic 3′ UTRs identified by pooled screening reproducibly enhance transient transgene expression across independent reporter contexts in CHO cells. (**A**) Expression profiles of benchmark control constructs (HBA1 and Empty) following transient transfection in CHO cells. EGFP and mCherry fluorescence was determined every 24 hours (hrs) for 96 hours total. Points represent individual experimental runs; lines and error bars indicate mean ± SEM EGFP/mCherry ratio across nine independent runs. (**B**) Normalized EGFP expression profiles for individually validated SUTR constructs. Stability-derived candidates are shown in blue, translation-derived candidates in orange, and non-enhancing candidates in gray. Different shades within each color group denote individual SUTR constructs. EGFP/mCherry ratios were normalized relative to the two control constructs (HBA1 and Empty) using the formula: Normalized EGFP expression (%) = (EGFP-[SUTR]-SV40pA − EGFP-SV40pA)/(EGFP-HBA1UTR-SV40pA − EGFP-SV40pA)*100. Points and error bars represent mean ± SEM of 3-4 biological replicates per construct. (**C**) Normalized EGFP expression at 72 hours for selected high-performing SUTRs identified (B). Bars are colored according to their originating screen (stability-derived, blue; translation-derived, orange). HBA1 and DDX1 are included as reference controls (gray). Bars represent mean ± SEM of 3-4 biological replicates per construct and points indicate individual biological replicates. (**D**) Normalized firefly luciferase activity measured at 48 hours following transfection of selected SUTRs shown in (C). Luciferase activity was normalized relative to the Empty control. Bars represent mean ± SEM and points indicate individual biological replicates (n = 4). (**E**) Correlation between mean normalized EGFP expression (72 hrs) and mean normalized luciferase (Fluc) activity (48 hrs) across constructs shown in (C) and (D). Each point represents a single 3′ SUTR construct. Colors correspond to the originating screen (stability-derived, blue; translation-derived, orange; controls, gray). The solid line denotes the linear trend; Spearman’s correlation coefficient (*ρ*) and corresponding *P* value are shown.

Validation of individually tested constructs demonstrated that most candidate SUTRs increased reporter expression relative to both endogenous and benchmark controls (Fig. 3B-C). Among stability-derived candidates, the median relative expression was 79-90 units above the Empty benchmark (defined as 0) across the 24-96 h, and 10.4-15.7-fold higher than DDX1. Several constructs exceeded the HBA1 benchmark (defined as 100) at one or more timepoints. Ten stability-derived SUTRs (SUTRs S12, S23, S11, S10, S19, S7, S24, S13, S17, S4) sustained relative expression levels between 150-200% over the 96 hour time course (Fig. 3B). S12 produced the strongest effect, reaching approximately 200% relative expression at 72 hours (Fig. 3C). All translation-derived candidates enhanced reporter expression relative to both Empty and DDX1 controls (median relative expression 58-66 units, 7.0-11.6-fold over DDX1), with several exceeding HBA1 at one or more time points (SUTRs T4, T11, T17, T23, T22; Fig. 3B). The strongest translation-derived construct, T11, reached approximately 118% of relative expression at 72 hours. Overall, the largest expression gains were observed among stability-derived candidates.

To determine whether these effects generalized across coding-sequence contexts, a subset of top-performing SUTRs was evaluated using a firefly luciferase reporter. Luciferase activity was measured 48 hours post-transfection, its empirically determined peak, and reported relative to the Empty control (Fig. 3D). Relative expression measurements obtained using EGFP and luciferase reporters were significantly correlated (*ρ* = 0.64, *P* = 0.028, Fig. 3E), indicating that SUTR-dependent gains were largely preserved across coding sequence contexts. Together, these findings demonstrate that SUTRs prioritized through pooled screening can reproducibly enhance protein expression when tested individually and retain their activity across distinct reporter contexts. These results support their use as engineering components for tuning transgene output in CHO cells.

### Top synthetic 3′ UTRs enhance stable transgene expression

To assess whether SUTRs that enhanced transient reporter expression could also improve stable transgene expression, the top-performing SUTR constructs validated in the firefly luciferase assay were integrated into CHO cells expressing either EGFP or a single-chain secreted Fc-fusion molecule. An alternative CHO production host was chosen for these studies to test UTR performance in a distinct, but industry-relevant background routinely used for stable clone generation. Evaluating both EGFP and Fc-fusion expression contexts also enabled assessment across cytosolic and secretory expression backgrounds. EGFP expression was assessed at day 5 of fed-batch cultures, a timepoint chosen for uniform viability across constructs (Supplementary Fig. S5A), while Fc-fusion productivity was evaluated in parallel shake-flask fed-batch runs at day 11. Expression levels in both experiments were benchmarked relative to the standard SV40 polyA configuration.

In stable EGFP pools, both stability-derived (blue) and translation-derived (orange) SUTRs increased EGFP reporter expression by 1.4- to 2.3-fold relative to the SV40 polyA control on day 5 (Fig. 4A; Supplementary Fig. S5B). T11 produced the largest increase, reaching 2.3-fold higher expression than the control (*P* < 0.05). Endpoint EGFP fluorescence measurements were reproducible across independent stable pools expressing the same 3’ UTR construct, with construct rankings remaining significantly correlated between pools (Supplementary Fig. S5C). Notably, relative expression levels in stable mini-pools positively correlated with transient EGFP measurements obtained at 72 hours (*ρ* = 0.71, *P* = 0.013; Fig. 4B), indicating that SUTR performance was broadly maintained following stable genomic integration and transfer to a distinct CHO production host.

**Figure 4.**
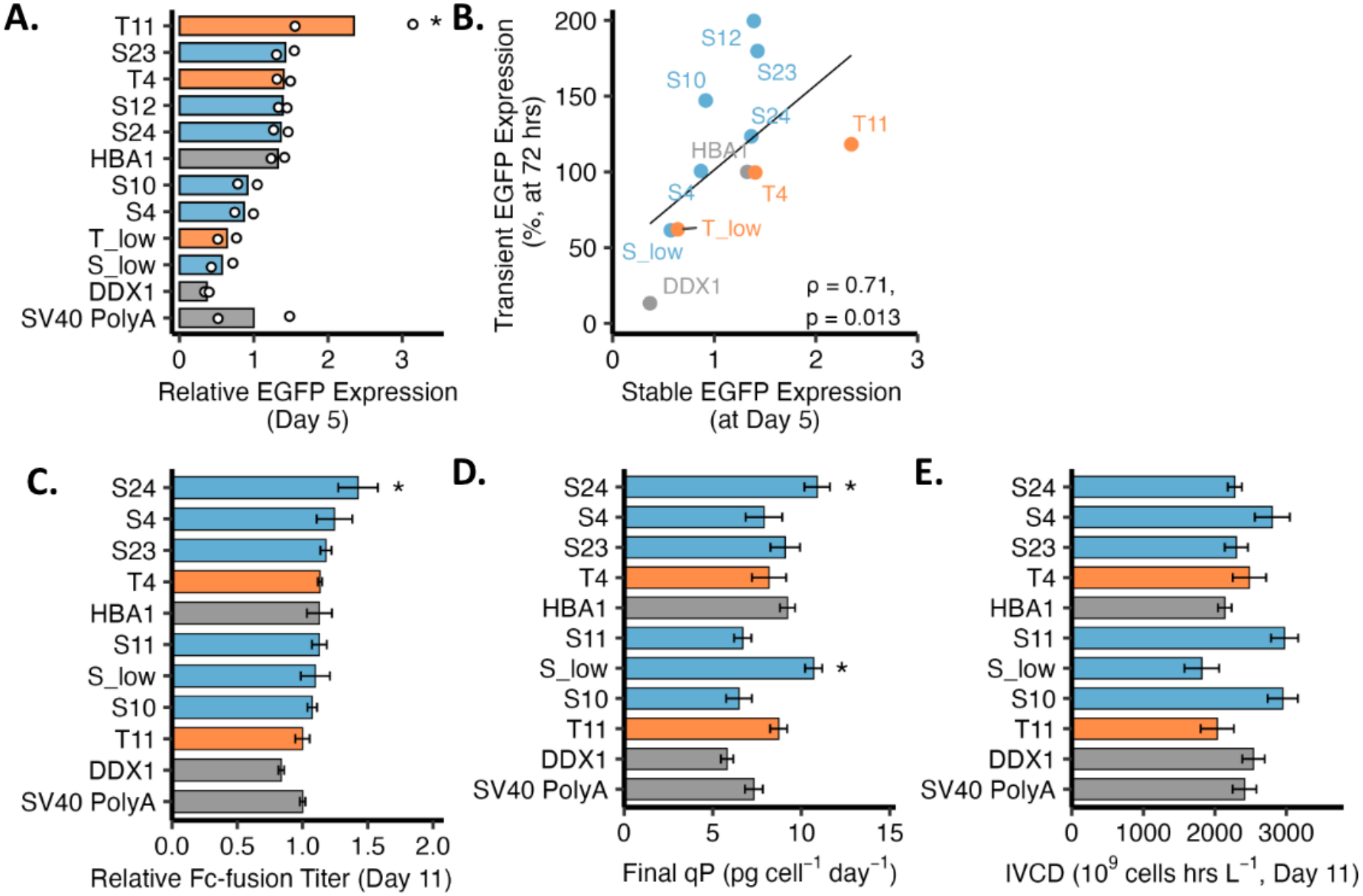
Synthetic 3′ UTRs improve recombinant protein production in stable CHO systems. (**A**) Relative EGFP expression CHO stable pools expressing selected synthetic 3′ UTR constructs downstream of EGFP at day 5 of fed-batch. Bars represent mean fluorescence per construct normalized to the mean of the SV40 polyA control. White dots indicate expression for two independent pools. One-way ANOVA followed by Dunnett’s post-hoc test versus SV40 PolyA was used to assess differences; stars indicate significance (\**P* < 0.05), all others not significant. (**B**) Correlation between mean normalized EGFP expression (at 72 hrs; n = 3-4 biological replicates) from transient screen and mean stable pool expression (relative to SV40 PolyA at day 5; n = 2 independent pools). Stability- and translation-derived SUTRs are shown in blue and orange, respectively; gray lines indicate control UTRs. Dashed line represents a linear fit with Spearman’s ρ and *P*-value indicated. (**C**) Relative secreted Fc-fusion titers for CHO stable pools expressing selected synthetic 3′ UTR constructs at 11 days post-transfection. Bars represent mean titer per construct normalized to the mean of the SV40 polyA control ± SEM of three independent pools. (**D**) Specific productivity (qP) for the same pools in (C) at 11 days post-transfection. Bars represent mean ± SEM of three independent pools. One-way ANOVA followed by Dunnett’s post-hoc test versus SV40 PolyA was used to assess differences; stars indicate significance (\**P* < 0.05), all others not significant. (**E**) Integrated viable cell density (IVCD) at day 11 (mean ± SEM). One-way ANOVA followed by Dunnett’s post-hoc test versus SV40 PolyA was used to assess differences; stars indicate significance (\**P* < 0.05), all others not significant.

SUTRs activity was further evaluated in stable pools expressing a secreted Fc-fusion protein. Several SUTRs increased the final protein titer relative to the SV40 polyA control, consistent with the stable EGFP results, although the highest-performing constructs differed between the recombinant protein formats (Fig. 4C; Supplementary Fig. S5D). S24 produced the largest effect, yielding a significant 1.4-fold relative increase at day 11. Consistent with this observation, S24 also exhibited significantly elevated specific productivity, a measure of protein production rate per cell (qP; Fig. 4D), indicating that improved protein accumulation was associated with increased cell-specific production. Although integral viable cell density (IVCD), a cumulative measure of viable culture biomass, varied among pools (1817-2974 × 10^9^ cells hrs L^-1^ ; Fig. 4E), viability profiles were broadly similar across cultures through day 9 and declined comparably thereafter (Supplementary Fig. S5E-F). As expected, Fc-fusion titer correlated strongly with IVCD (*ρ* = 0.83, *P* = 9.7e-8; Supplementary Fig. S5G), reflecting the contribution of culture biomass to overall protein yield. RT-qPCR measurements of S24 and S4 Fc-fusion-SUTR constructs demonstrated increased transcript persistence and estimated mRNA half-lives relative to the SV40 PolyA construct, supporting enhanced mRNA stability as a contributing factor to the improved protein expression observed for these constructs (Supplementary Fig. S5H).

Together, these findings demonstrate that SUTRs identified through pooled screening retain activity following stable genomic integration and enhance expression of both intracellular and secreted proteins across industrially relevant CHO hosts. The concordance between transient and stable expression, and the enhanced expression observed across different transgenes, supports the utility of pooled screening for identifying SUTRs that perform consistently across multiple production-relevant contexts.

## DISCUSSION

Mammalian 3′ UTRs contain diverse regulatory elements that influence mRNA stability, translation, and protein output, yet they remain comparatively underutilized as engineering components for controlling transgene expression. This is due in part to an incomplete understanding of the sequence-function relationships that govern post-transcriptional regulation. In this study, we combined transcriptome-scale measurements of mRNA stability and translation efficiency with combinatorial library design and pooled library high-throughput screening to develop a framework for synthetic 3′ UTR engineering in CHO cells. Endogenous motifs associated with transcript stability and translation were assembled into a library of more than 3 million synthetic architectures, enabling systematic exploration of post-transcriptional sequence space. Functional screening identified synthetic 3′ UTRs that enhanced reporter expression, and candidates selected from this screening retained activity across independent reporters, stable genomic integration, and production-relevant CHO expression systems. These findings demonstrate that endogenous regulatory features can be leveraged to guide the design of synthetic mammalian 3′ UTRs that enhance transgene expression in CHO cells.

A central observation from both the endogenous and synthetic datasets was the relatively weak coupling between mRNA stability and translation efficiency (Fig. 1C; Fig. 2D). This suggests that transcript stability and translational output represent partially distinct regulatory axes that can be independently shaped through 3′ UTR sequence composition [8, 10, 16]. Consistent with this interpretation, stability- and translation-associated motifs formed non-overlapping motif sets, and synthetic architectures spanning a broad range of stability and translation phenotypes were generated by recombining these endogenous sequence elements. These findings are consistent with recent large-scale analyses of endogenous mammalian 3′ UTRs, which suggest that post-transcriptional regulation emerges from complex interactions among multiple sequence features rather than from individual regulatory elements in isolation [16]. Within this framework, endogenous motifs may be viewed less as independently acting modules and more as regulatory building blocks whose effects depend on the surrounding sequence context.

Previous massively parallel studies have investigated 3′ UTR regulation using either endogenous sequence libraries or synthetic motif-based designs. While endogenous tiling approaches preserve native sequence context and have successfully identified determinants of mRNA stability, localization, and expression, they are inherently limited to naturally occurring architectures [10, 44]. In contrast, fully synthetic or randomized libraries enable broader exploration of sequence space and motif interactions, yet can be difficult to relate back to endogenous regulatory programs [45, 46]. The semi-synthetic framework described here attempts to bridge these approaches by recombining endogenous regulatory features into novel architectures, thereby expanding the diversity of sequence contexts that can be explored while retaining a direct connection to naturally occurring post-transcriptional regulatory elements. Importantly, both motif discovery and functional screening were performed in CHO cells, enabling library design to be informed by regulatory features operating within a biomanufacturing-relevant host rather than being extrapolated from human or model-cell datasets. The cell-context-specific approach may be particularly advantageous given the dependence of 3′ UTR activity on the abundance and activity of endogenous RNA-binding proteins and other trans-acting factors [7, 18].

Although both screening approaches identified expression-enhancing candidates, the largest increases in protein output were generally observed among stability-derived SUTRs. Several factors may contribute to this observation. First, construct-level translation efficiency measurements were substantially noisier than mRNA stability measurements within the highly complex pooled library, which may have reduced the precision of candidate prioritization. Nevertheless, candidate translation-derived SUTRs enhanced expression relative to the benchmark controls during independent validation, demonstrating that the consensus ranking strategy was able to recover functionally relevant candidates despite the increased measurement noise. Second, increased mRNA stability may produce larger cumulative gains in protein accumulation during transient expression experiments, as relatively modest increases in transcript persistence can result in greater protein output over time [47]. Consistent with this hypothesis, RT-qPCR measurements of representative stability-derived SUTRs confirmed prolonged transcript persistence relative to the SV40 PolyA construct, supporting enhanced mRNA stability as an important contributor to the improved expression (Fig.S4H). However, these data do not exclude additional contributions from altered translation, and dissecting the relative contribution of these mechanisms was beyond the scope of the present study.

SUTRs prioritized through the pooled screening approach retained activity across multiple expression contexts, including transient and stable expression formats (Fig. 3E), distinct CHO host backgrounds (Fig. 4B), and both intracellular and secreted protein products (Fig. 4A, C). The magnitude of enhancement varied between proteins, with relative performance broadly maintained across several validation assays. Although validation was performed in pooled stable cell populations, the SUTRs remain encoded within the transgene and therefore would be expected to retain their regulatory activity following clonal isolation. However, clone-specific differences in integration site, transgene copy number, and host cell physiology may influence the magnitude of observed expression differences. These findings suggest that pooled screening can identify synthetic 3′ UTR architectures with predictive value beyond the discovery context. The consistent relative expression enhancements observed across different proteins, CHO host backgrounds, and expression formats suggests that the identified SUTRs capture regulatory properties that are robust to changes in expression context, supporting their portability for recombinant protein production.

For mammalian biomanufacturing, the ability to tune protein expression at a post-transcriptional level may complement existing approaches based on promoters, codon optimization, or secretion pathway engineering [20, 48, 6]. More recently, studies from Mayr and colleagues have highlighted the broader roles for 3′ UTRs in regulating mRNA localization, protein complex assembly, and protein function through recruitment of specific RNA-binding proteins and localized translation environments [49–51]. Viewed in this context, synthetic 3′ UTRs may ultimately provide opportunities not only to modulate protein abundance, but also to influence where and how proteins are produced within the cell. Although the present study focused on expression output, future synthetic UTR designs could incorporate localization- or trafficking-associated elements to coordinate protein production with downstream folding, assembly, or secretory pathways [49]. Control at this level may be particularly relevant for complex recombinant proteins that require coordinated expression of multiple polypeptide chains, where imbalances in subunit abundance can affect assembly, secretion, and final product yield [52]. The observation that optimal synthetic 3′ UTR performance varied across reporter systems suggests that regulatory requirements are likely product-specific, raising the possibility that customized post-transcriptional architectures could be developed for particular protein classes.

Several limitations should be considered when interpreting these findings. First, all motif discovery and screening experiments were performed in CHO cells, and the extent to which the identified motifs and SUTRs generalize to other mammalian hosts remains unclear. Regulatory activity of 3′ UTRs is highly influenced by cellular context, including abundance of RNA-binding proteins, miRNAs, and other trans-acting factors [32, 53]. Consequently, the SUTRs identified here may exhibit different behaviors in alternative cell types or physiological conditions. Rather than representing a limitation of 3′ UTR engineering, context-dependence of SUTR architectures may provide opportunities for the development of cell-type or condition-specific regulatory elements.

While the present study focused on biomanufacturing-relevant CHO contexts, the framework described here could be readily applied to additional cellular backgrounds to identify context-specific synthetic 3′ UTRs for applications ranging from biomanufacturing and synthetic biology to gene and mRNA-based therapeutics. Furthermore, the present study focused on recombinant protein expression and did not assess product quality attributes, such as glycosylation or aggregation. 3’ SUTRs were selected to modulate mRNA stability or translation efficiency, and changes in these post-transcriptional processes may influence downstream protein folding, processing, and secretion. Similar considerations have been highlighted for engineered 5’ UTRs in CHO cells, where regulatory elements improved protein productivity while maintaining comparable product quality [6]. Whether 3’ SUTRs impact product quality attributes remains to be determined and represents an important future direction.

Second, although motif frequencies remained associated with stability within the synthetic library, this study does not establish causal roles for individual motifs or define the molecular mechanism through which they act. The observed regulatory effects likely arise from the combined contribution of multiple sequence features, including motif identity, copy number, spacing, local sequence composition, RNA secondary structure, and higher-order interactions between multiple regulatory elements [7, 12, 45]. Future studies combining systematic motif perturbation with functional screening may help resolve how specific sequence elements and higher-order motif interactions contribute to regulatory outcomes. Future integration of larger datasets and predictive modeling approaches may improve the ability to identify productive motif combinations and enable precise design of synthetic post-transcriptional elements within 3′ UTRs [54, 55]. Finally, only a limited number of recombinant proteins were evaluated in this study. A broader assessment across diverse recombinant proteins, particularly complex secreted and multi-chain proteins, will be required to determine the generality of the identified SUTRs and to define the extent to which optimal 3′ UTR architectures are product dependent. Despite these limitations, the framework presented herein provides a scalable approach for integrating endogenous regulatory information with high-throughput pooled library screening to engineer mammalian 3′ UTRs.

Overall, this study combines endogenous regulatory feature discovery with combinatorial library design and high-throughput pooled screening for the engineering of mammalian 3′ UTRs. Synthetic 3′ UTRs identified through this approach enhanced transgene expression across multiple reporter systems and retained activity following stable genomic integration in production-relevant CHO hosts. More broadly, these findings support the use of semi-synthetic architectures as a strategy to enhance mammalian gene expression.

## ACKNOWLEDGEMENTS

We acknowledge IT Services at The University of Sheffield for the provision of services for High Performance Computing. The Hidex plate reader was funded by the Wellcome Trust [213501/Z/18/Z].

## AUTHOR CONTRIBUTIONS

M.F.: Investigation; Methodology; Formal Analysis; Data Curation; Software; Visualization; Writing – original draft; Writing – review & editing.

C.V.: Methodology; Software; Validation; Writing – review & editing. G.T.: Conceptualization; Writing—review & editing.

S.N.S.: Conceptualization; Methodology; Writing – review & editing; Supervision. S.J.G.: Conceptualization; Writing – review & editing.

D.H.: Writing – review & editing; Supervision.

S.W.: Conceptualization; Methodology; Supervision (Laboratory); Funding acquisition; Writing—review & editing.

I.S.: Conceptualization; Methodology; Supervision (Computational); Software; Data Curation; Funding acquisition; Writing—review & editing.

## CONFLICT OF INTEREST

This work was supported by Biopharmaceutical Development, AstraZeneca. Authors S.N.S., G.T., S.J.G., and D.H. are employees of AstraZeneca and may own stock or stock options in AstraZeneca. Authors I.S. and S.W. are inventors on a patent application GB2610023.0. relating to technologies described in this manuscript.

## FUNDING

This project was funded by BBSRC [BB/W509954/1] and AstraZeneca, UK.

## DATA AVAILABILITY

Raw sequencing datasets and processed data tables in this article have been submitted to the NCBI Gene Expression Omnibus (GEO) under accession number GSE356203.

## Notes

https://doi.org/10.5281/zenodo.24683477

https://www.ncbi.nlm.nih.gov/geo/query/acc.cgi?acc=GSE356203

