## Supplementary Figures for "Synthetic 3′ Untranslated Regions Derived from Endogenous Motifs Enhance Protein Expression in Mammalian Cells"

### SUPPLEMENTARY FIGURE S1

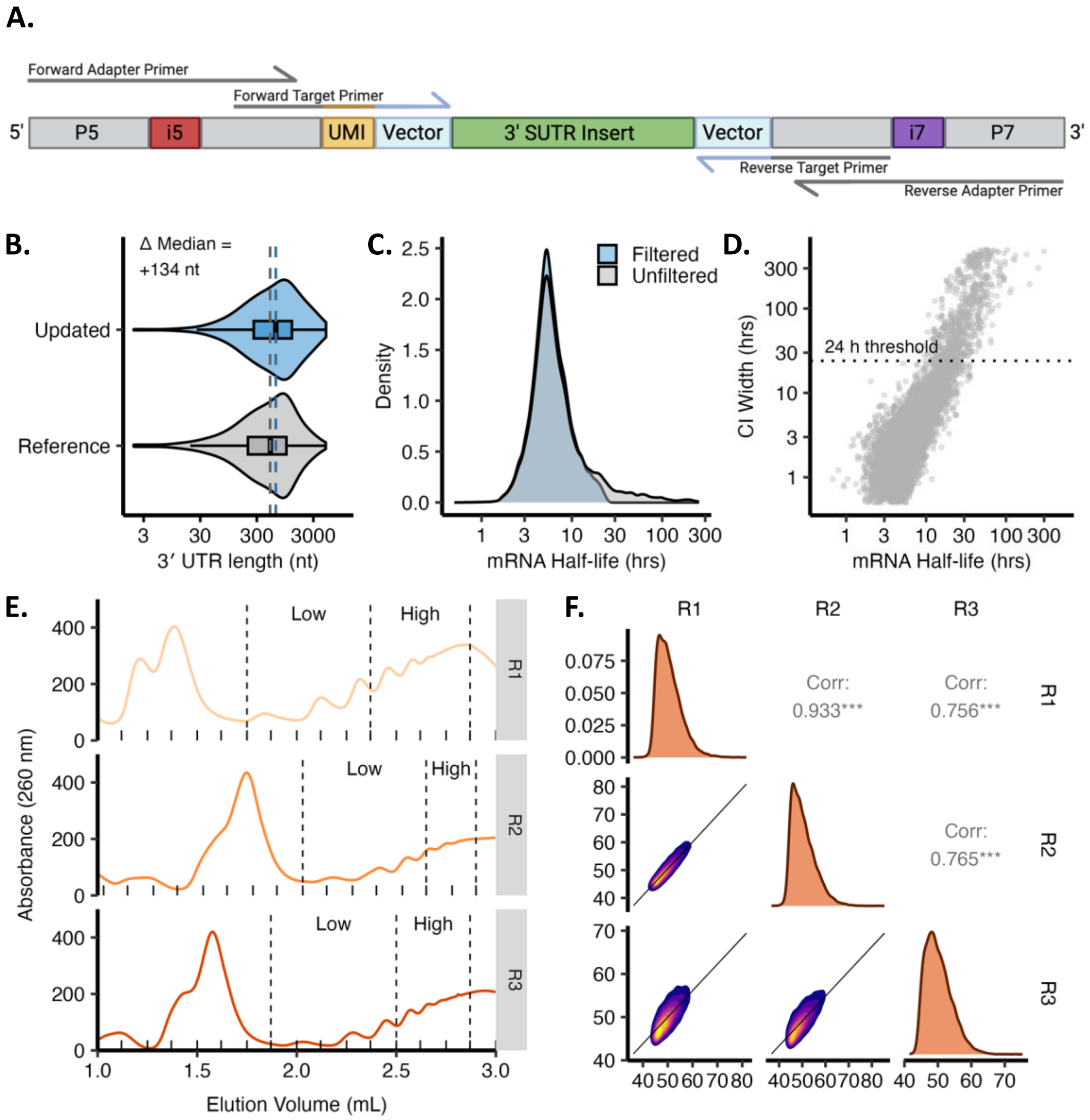



**Supplementary Figure S1.** Quality control and validation of transcriptome-wide mRNA stability and translation measurements in CHO cells. (**A**) Architecture of the QuantSeq-Flex sequencing library used to quantify mRNA abundance of SUTRs. The library was reverse transcribed and second strand synthesis was performed with primers targeting common vector sequences flanking each SUTR and containing sequencing primer binding sites and a 5’ unique molecular identifier (UMI, 8 bp). The library members were amplified with primers complementary to the sequencing primer binding sites to introduce unique dual sample indexes (i5/i7) and the full Illumina flow cell binding sites (P5/P7). Full primer sequences are available in Supplementary Data 1. (**B**) Distribution of annotated 3′ UTR lengths before (gray, n = 11,928 unique transcripts) and after (blue, n = 17,906) refinement of Ensembl annotations using SLAM-seq 3′ end reads. Boxplots indicate medians and interquartile ranges. Dashed vertical lines indicate median UTR lengths. (**C**) Distribution of mRNA half-life estimates in hours (hrs) before (gray, n = 12,144) and after (blue, n = 10,402) quality filtering. (**D**) Bootstrap confidence interval width as a function of fitted mRNA half-life. Each point represents an individual transcript. The dotted line indicates the 24 hour confidence interval threshold used for filtering. (**E**) Absorbance profiles (260 nm) from sucrose density gradients for TrIP-seq. Tick marks indicate individual fractions collected during polysome profiling. Vertical dashed lines indicate fractions pooled into low-polysome (2-4 ribosomes) and high-polysome (5+ ribosomes) samples for RNA sequencing. (**F**) Pairwise comparisons of translation efficiency (TE) estimates across biological replicates. Lower panels show pairwise 2D density plots with linear regression fits, diagonal panels show replicate-specific TE distributions, and upper panels indicate Pearson correlation coefficients.

### SUPPLEMENTARY FIGURE S2

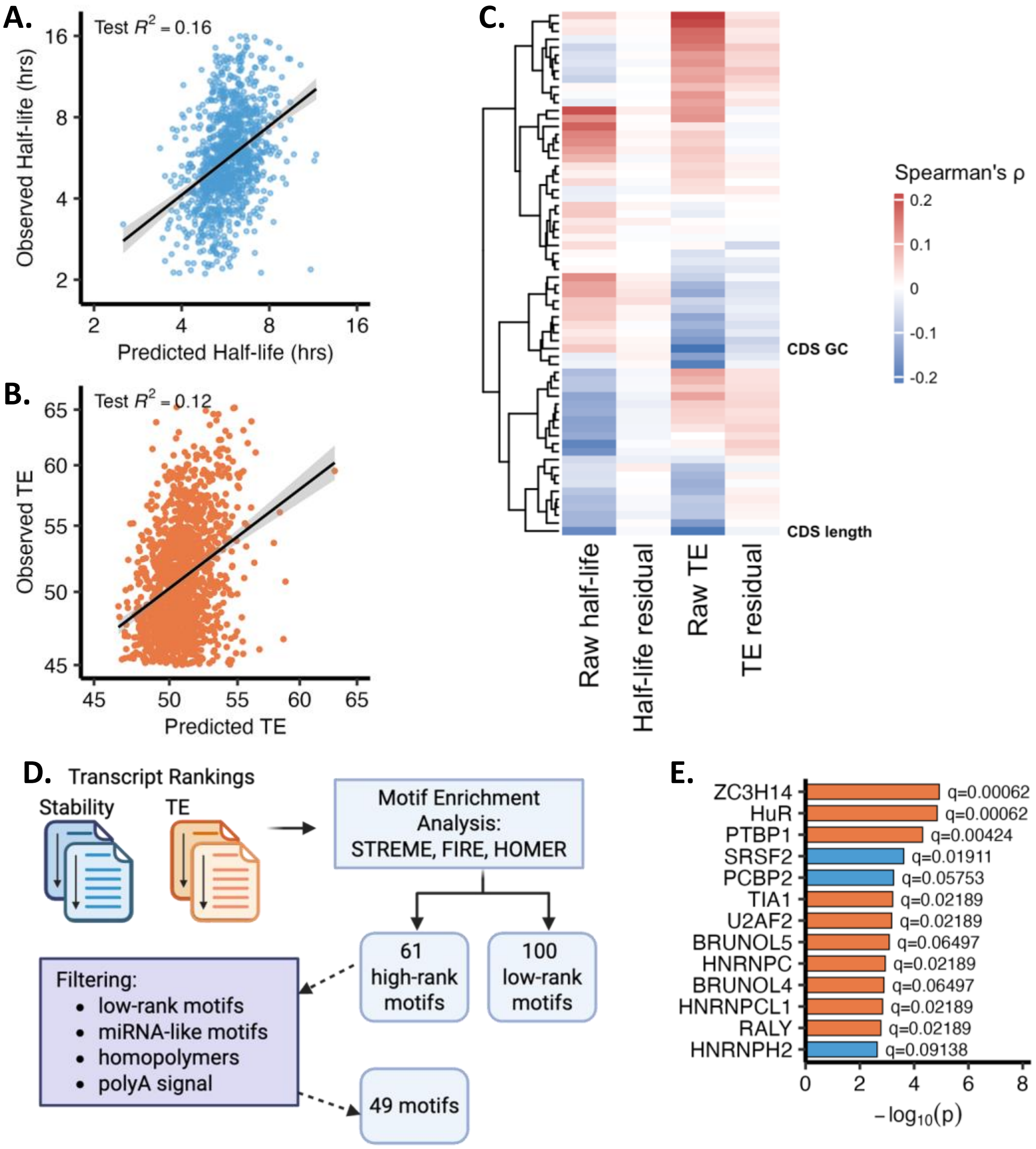


**Supplementary Figure S2.** Residual analysis of coding-sequence-associated effects from LASSO regression modeling prior to 3′ UTR motif discovery. (**A**) Observed versus predicted mRNA half-life (hours, hrs) in the held-out test set. (**B**) Observed versus predicted translation efficiency (TE) in the held-out test set. Points represent individual SUTRs. The solid line shows the linear fit and the shaded region represents the standard error of the fit. Test-set $R^2$ is indicated. (**C**) Heatmap of Spearman correlations between CDS-derived features and raw or residualized transcript rankings. Rows represent CDS length, CDS GC content, and codon-frequency features; only CDS length and CDS GC are labelled for clarity. Columns correspond to raw and residualized rankings for each transcript property. (**D**) Overview of the motif discovery and filtering pipeline. Transcripts were ranked according to mRNA stability or translation efficiency (TE), or residuals from LASSO regression of codon frequencies and CDS length on those metrics. 3′ UTR sequences from the upper and lower 20% of each ranking were analyzed with STREME, FIRE, and HOMER. Across all analyses, 61 motifs associated with high-ranking transcripts and 100 motifs associated with low-ranking transcripts were identified. High-ranking motifs were filtered to remove motifs enriched among low-ranking transcripts, motifs resembling miRNA seed sequence, homopolymeric sequences, and the canonical polyadenylation (polyA) signal motif. Remaining motifs were consolidated by sequence similarity, yielding a final set of 49 non-redundant motifs. (**E**) Top RNA-binding proteins whose reported binding motifs matched enriched sequence motifs in 3′ UTRs associated with increased mRNA stability (blue) or translation efficiency (orange). Bar lengths indicate motif match significance (-log10 p-values). Only motif matches passing a FDR threshold $q < 0.1$ are shown.

### SUPPLEMENTARY FIGURE S3

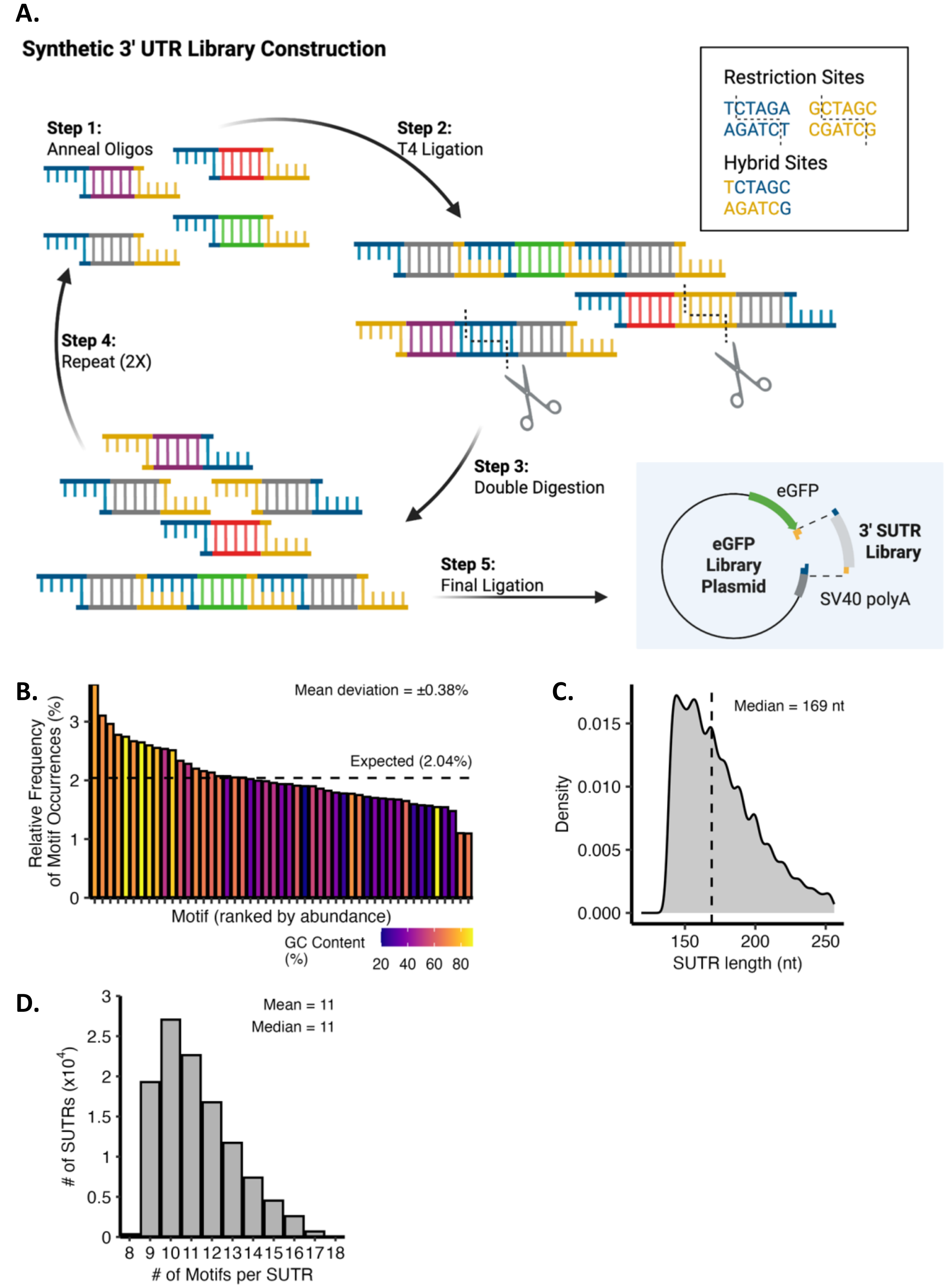



**Supplementary Figure S3.** Construction and composition of the synthetic 3′ UTR library. **(A)** Schematic overview of the iterative ligation-based assembly strategy used to generate the synthetic 3′ UTR library. Short single stranded oligonucleotides containing the defined motifs were annealed into double stranded oligonucleotides then assembled by ligation in a stepwise manner to create combinatorial UTR fragments. Fragments were digested with restriction enzymes (shown at right) to facilitate directional assembly of motifs, then ligated into the EGFP library vector downstream of the coding sequence and upstream of the SV40 polyadenylation signal. (**B**) Frequency distribution of individual motifs occurrences across the synthetic UTR library, colored by GC content. Each bar represents the relative abundance of a unique motif within the library. The dashed line indicates the expected uniform representation (2.04%). The mean deviation from expected is indicated. The GC content color scale ranges from cool (blue, lower GC) to warm (yellow, higher GC). (**C**) Distribution of synthetic UTR lengths determined from pilot sequencing of the plasmid SUTR library. The dashed line indicates the median SUTR length in nucleotides (nt). (**D**) Distribution of the number of motifs per synthetic 3′ UTR determined from pilot sequencing of the plasmid SUTR library. Mean and median number of motifs per SUTR was 11.

### SUPPLEMENTARY FIGURE S4

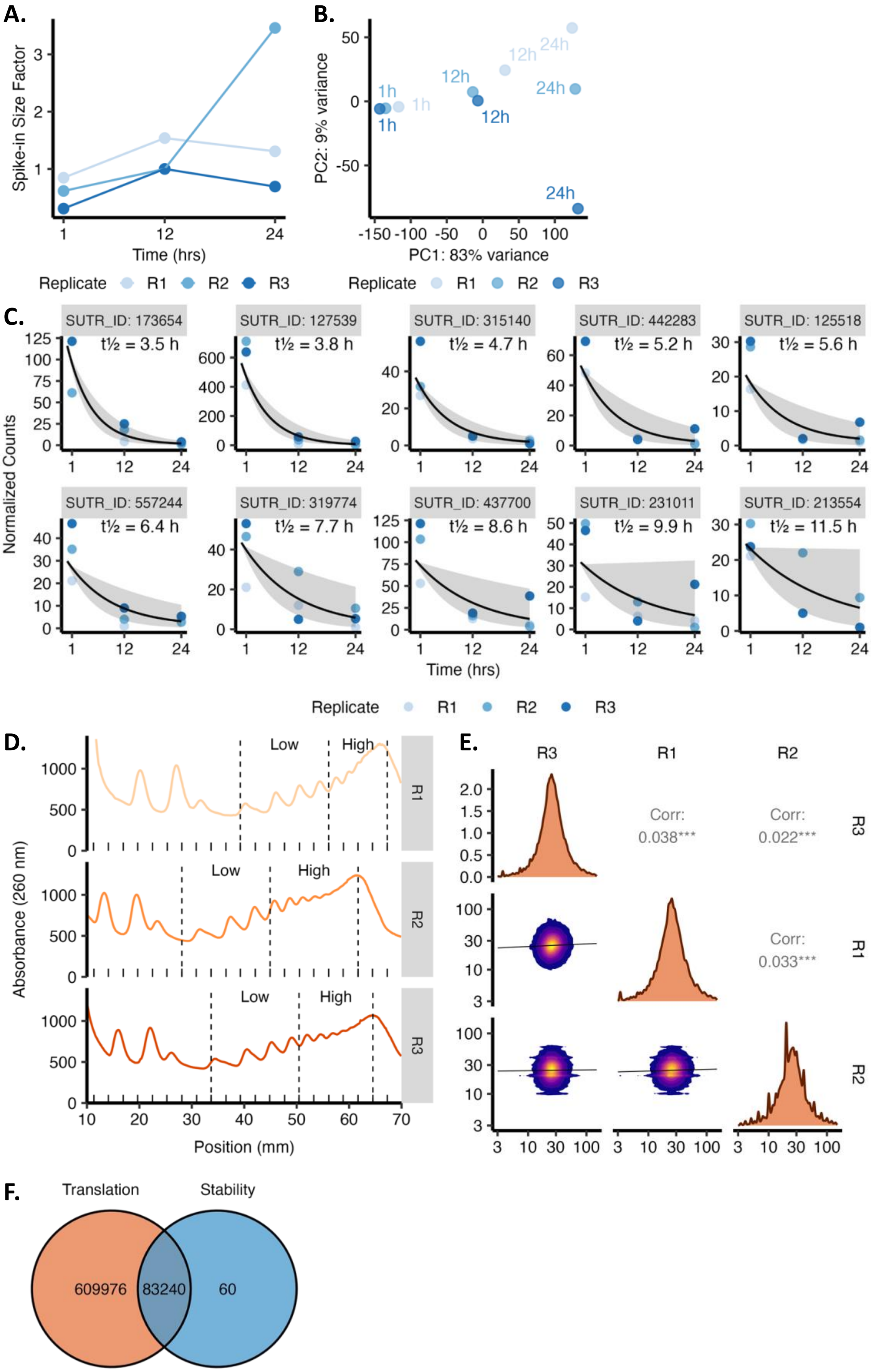

**Supplementary Figure S4.** Validation of IVT Stability and Translation Screens. (**A**) Spike-in-derived size factors calculated for each sample. Points indicate individual samples, and lines connect samples from the same replicate. (**B**) Principal component analysis (PCA) of spike-in-normalized mRNA abundance. Replicates are color-coded and time points (1 hrs, 12 hrs, 24 hrs; hours) are labeled directly for each sample. (**C**) Normalized mRNA abundance over time for a representative sample of SUTRs. Points represent individual samples, lines indicate fitted decay trajectories, and shaded gray regions show 95% confidence intervals from the model fit. (**D**) Absorbance (260 nm) of sucrose density gradients for three replicates of the translation assay. Tick marks indicate individual fractions (~400 uL) and vertical dashed lines indicate polysome fractions that were pooled into Low (2-4) and High (5+) samples used for RNA library preparation. (**E**) Pairwise comparisons of log10-transformed TE values across replicates. Lower panels show 2D density plots with linear regression fits; diagonal panels show replicate-specific TE distributions; upper panels indicate Pearson correlation coefficients between replicate TE values. (**F**) Venn diagram showing the overlap between the synthetic 3’ UTRs measured in the translation efficiency and mRNA stability screens. The intersection represents constructs quantified in both assays (n = 83,240).

### SUPPLEMENTARY FIGURE S5

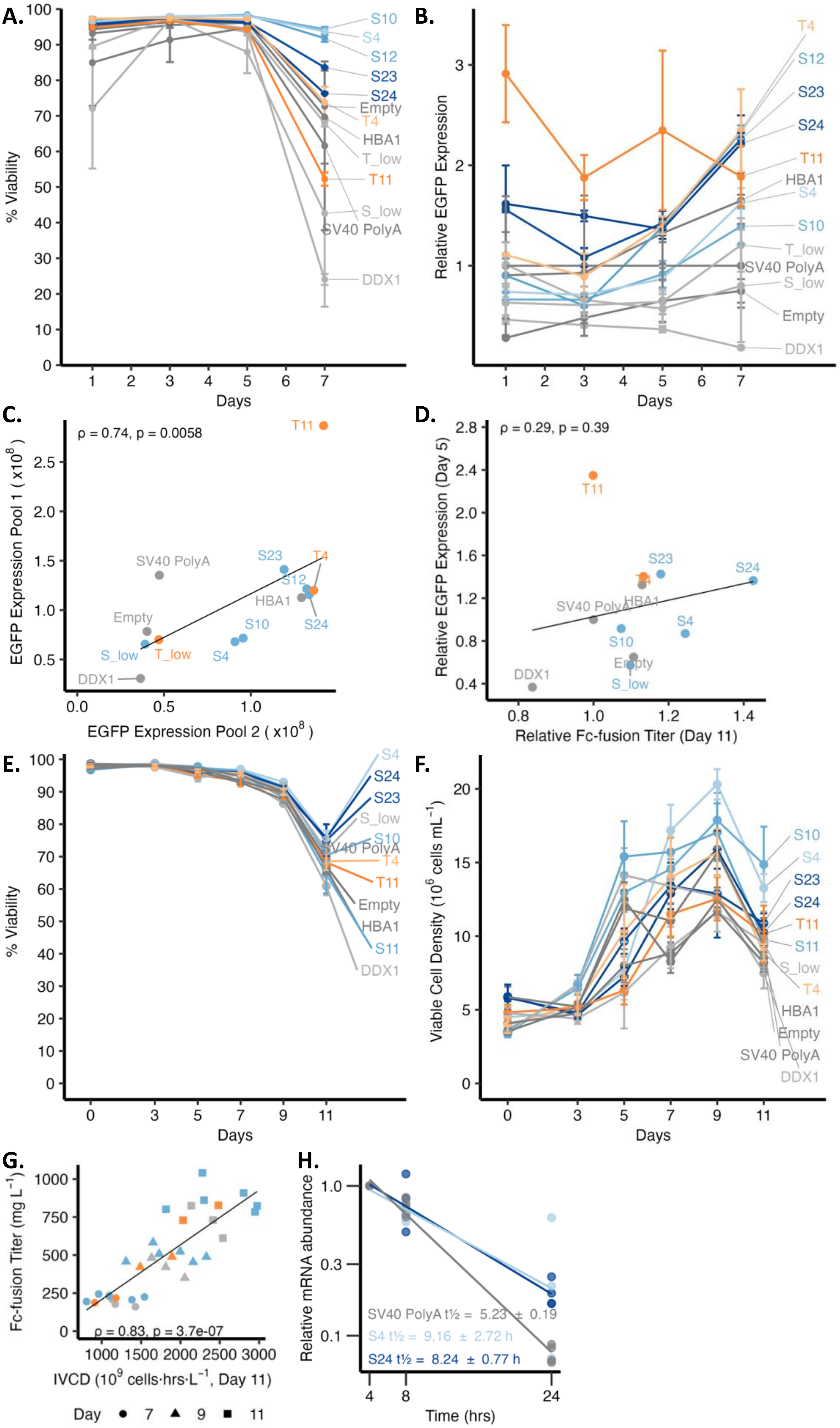

**Supplementary Figure S5.** Reproducibility and growth characterization of stable CHO pools expressing SUTR constructs. (**A**) Viability (%) of CHO pools stably expressing EGFP-SUTR constructs over time. Data represent mean ± SEM of two independent pools. (**B**) EGFP expression normalized to the Empty control in the same stable pools over time. Data represent mean ± SEM of two independent pools. (**C**) Correlation of endpoint (day 5) EGFP fluorescence between independent pools expressing the same 3’ UTR constructs. Each point represents a single 3’ SUTR; colors correspond to the originating screen (blue = stability, orange = translation, gray = control). The solid line represents a linear regression fit. Spearman’s $\rho$ and *P* value are indicated. (**D**) Correlation between stable EGFP expression (relative to SV40 polyA, Day 5) and recombinant Fc-fusion titer (relative to SV40 polyA, Day 11). Each point represents an independent SUTR construct; colors denote originating screen (stability-derived, blue; translation-derived, orange; controls, gray). The solid line represents a linear regression fit. Spearman’s $\rho$ and *P* value are indicated. (**E**) Viability (%) of stable CHO pools expressing SUTR constructs over time. Data represent mean ± SEM of three independent pools. (**F**) Viable cell density of the same CHO pools shown in (E). Data are represented as mean ± SEM of three independent pools. (**G**) Correlation between viable cell density (IVCD; 10^9 cells hours (hrs) $L^{-1}$, Day 11) and Fc-fusion protein titer (mg $L^{-1}$, Day 11) in stable CHO pools expressing SUTR constructs. Each point represents an independent pool; symbol shape indicates harvest day (circles, Day 7; triangles, Day 9; squares, Day 11), and colors denote originating screen (stability-derived, blue; translation-derived, orange; controls, gray). The solid line represents a linear regression fit. Spearman’s $\rho$ and *P* value are indicated. (**H**) Relative mRNA abundance of Fc-fusion transcripts measured by RT-qPCR at 4, 8, 24 hours post-transfection and normalized to *MMADHC* levels. Relative transcript abundance was calculated using the ΔΔCt method with transcript levels at 4 hours used at the reference. Data represent 3-4 biological replicates for constructs containing the AZ control 3’ UTR (gray), S24 (dark blue), and S4 (light blue) synthetic 3’ UTRs. Solid lines indicate exponential decay models fitted to the log-transformed relative transcript abundance data. Apparent mRNA half-lives ($t_{1/2}$ ; hrs) were estimated from the fitted decay constants and are shows as ± standard error.
